# ConnInfPy: a Python framework for permutation-based statistical inference on brain-connectivity matrices

**DOI:** 10.64898/2026.12.28.777090

**Authors:** Irina Knyazeva, Tatiana Medvedeva, Maxim Korelov, Maxim Kireev, Alexander Korotkov, Denis Cherednichenko

**Affiliations:** N.P. Bechtereva Institute of the Human Brain, ul. Akademika Pavlova 9, St. Petersburg, 197376, Russia

**Keywords:** Functional connectivity, Network-Based Statistic, Threshold-Free Network-Based Statistics, permutation inference, Freedman–Lane, ComBat

## Abstract

Group-level inference on fMRI-based human brain functional connectomes tests thousands of correlated edges, where true effects may be focal, connected, or aligned with functional systems. Choosing among edge-, component- and block-level methods, or checking sensitivity across them, often requires separate tools. **ConnInfPy** is an open-source Python package that combines these methods in one framework. It supports general linear models with nuisance covariates, Freedman–Lane permutation, and optional ComBat site harmonization. Implemented methods include edge-wise correction, the Network-Based Statistic (NBS), constrained NBS, and exact piecewise Threshold-Free Network-Based Statistics (TFNBS) with its two block-prior variants. ConnInfPy projects results onto the Human Brainnetome Atlas and optional morphological templates, generating connectograms and BrainNet Viewer exports. The shared calculations were consistent with MATLAB NBS, Permutation Analysis of Linear Models (PALM), and neuroCombat within expected numerical and sampling error. In complete-null simulations, the rejection rate did not exceed **0.05** after adjustment. Across ten simulated topologies, recovery and localization depended on the underlying effect pattern and none of the methods showed complete superiority. Compiled exact integration and parallel execution keep permutation inference fast. Even the slowest method, a covariate-adjusted TFNBS GLM on **400** regions and **60** participants, completed **5**,**000** permutations in under a minute on a 18-core workstation. Real multi-site and paired resting-state analyses illustrate model selection, sensitivity checks, and anatomical reporting.

## 1 Introduction

Human brain functional magnetic resonance imaging (fMRI) data is widely used for group-level connectivity analysis. Such analysis tests whether interregional associations vary with experimental conditions, task performance, personality, or clinical status. Typically, each participant’s data are represented by a matrix of pairwise correlations computed from the regional fMRI time series. Such a correlation-based undirected connectome with *N* regions of interest (ROIs) contains *N* (*N* − 1)*/*2 distinct edges, or 19,900 edges for a 200-region anatomical parcellation of the brain. Therefore, thousands of unique edges characterize each subject, even when a moderate-resolution parcellation is applied. These edges capture distributed connectivity patterns, but correcting for thousands of edge-wise comparisons can substantially reduce statistical power. Additionally, brain networks exhibit several organizational features, including modular structure, highly connected hub regions, and rich-club organization (Bullmore & Sporns, 2009; van den Heuvel & Sporns, 2011). Connectivity differences may involve isolated edges or extend across connected subnetworks or functional systems, while edge-wise tests assess each connection separately and therefore do not consider such extended effects. Thus, grouping edges by functional system or structural connectivity can improve sensitivity when the resulting group matches the pattern of differences in functional connectivity associated with task related changes, clinical status, or other experimental conditions.

Statistical methods that consider the network organization differ in how they treat edges: individual edges, their aggregation to connected components, or predefined subnetworks. For example, the Network-Based Statistic (NBS; Zalesky et al., 2010) groups edges that exceed a chosen threshold into connected components. Each component receives a corrected *p*-value based on either its extent (the number of connected edges) or, in implementations that score intensity, the summed excess of its edge statistics above the threshold. The selection of a threshold can affect both the sensitivity of NBS and which edges belong to the resulting component (Zalesky et al., 2010). In contrast, the Threshold-Free Network-Based Statistics (TFNBS) method (Baggio et al., 2018) adapts the enhancement of threshold-free clusters (Smith & Nichols, 2009) to assess each edge in a range of thresholds. A high score can arise from a large statistic at an isolated edge or from membership in a large component over a range of thresholds. The corrected *p*-value applies to the enhanced edge score. TFNBS removes the need for a single cluster-forming threshold, but it is not parameter-free. Its scores depend on the exponents for component extent (*E*) and threshold height (*H*) (Baggio et al., 2018; Hao et al., 2024; Vinokur et al., 2023). Another approach, constrained NBS (cNBS; Noble & Scheinost, 2020), groups edges into blocks defined by established functional brain systems(Thomas Yeo et al., 2011). It compares the mean signed edge statistic for each block with a block-specific permutation distribution, then corrects for multiple comparisons between blocks. Consequently, the corrected *p*-value applies to the whole block. Averaging favors the detection of changes in functional connectivity in the same direction across a block. Accordingly, this procedure can dilute the sparse effects distributed across blocks, and effects of opposite signs within a block can cancel each other out.

The distinction between the above mentioned approaches is particularly important when reporting and displaying results. Brain morphological information can be used to identify the anatomical location of separate ROIs or their combination within an NBS component, while the corrected *p*-value is applied to a single ROI or to a component consisting of united ROIs. Therefore, in practice, fitting the model, testing the network structure, and describing the anatomy are often implemented in separate toolboxes. Fixed-threshold NBS is available in the MATLAB NBS Toolbox (Zalesky et al., 2010), NBS and TFNBS are available in MRtrix3 (Tournier et al., 2019), and linear modeling and anatomical contextualization are presented in BrainStat (Larivière et al., 2023). Working across these tools makes it difficult to keep preprocessing, nuisance covariates, and design-appropriate permutations consistent. That fragmentation complicates both the choice of the right inferential unit and the running of alternative methods as a part of sensitivity analysis within the same framework.

To address this gap, in the current study we present ConnInfPy, an open-source Python package for permutation-based statistical inference on brain-connectivity matrices. It brings together the edge-wise, component-level, threshold-free, and functional-block options for functional brain connectomics based on the analysis of functional connectivity fMRI-data into one statistical modeling and anatomical reporting workflow. ConnInfPy supports one-sample, independent-group, and paired designs for statistical inference. For general linear models (GLMs), one can include nuisance covariates and test contrasts using Freedman-Lane residual permutations. Multi-site analysis can also use ComBat harmonization before model fitting (Fortin et al., 2018, 2017; Johnson et al., 2007). For a fixed design, each permutation method uses the same observed and resampled edge statistics to build its own reference distribution. ConnInfPy integrates TFNBS scores analytically between successive distinct edge weights above a starting threshold. It also introduces two variants for effects that occupy the same functional block without necessarily forming a single connected component. Network-Informed TFNBS (NI-TFNBS) uses the cNBS block partition (Noble & Scheinost, 2020), weighting each suprathreshold edge by the block’s suprathreshold count scaled for block size. Functional Block Clustering TFNBS (FBC-TFNBS) adapts an idea from spatial pairwise clustering, in which two suprathreshold connections are neighbors when both pairs of their endpoints lie close together in space (Zalesky et al., 2012). FBC-TFNBS replaces spatial proximity with membership in the same pre-defined functional block and requires a minimum number of suprathreshold edges in that block before they contribute support. Both methods return a corrected *p*-value for each enhanced edge score.

ConnInfPy also provides an optional anatomical reporting and visualization layer. Results can be projected onto the Human Brainnetome Atlas (BNA-246; Fan et al., 2016) with optional cerebellar coverage from the Spatially Unbiased Infratentorial Template (SUIT; Diedrichsen et al., 2009). This layer flags mixed or unassigned parcels and distinguishes positive coupling from anticorrelation and sign reversals. For results computed in ConnInfPy, tables and figures retain whether statistical support applies to an edge, a component, or a block. The same connectograms can be drawn from an externally computed binary adjacency or *p*-value matrix without running permutations; in that case, the user declares the inferential unit and the correction. The Python API, command line, and Streamlit application share the same inference and reporting routines.

In reference comparisons, ConnInfPy reproduced the component identified by the MATLAB NBS Toolbox (Zalesky et al., 2010). Edge statistics and corrected *p*-values are consistent with Permutation Analysis of Linear Models (PALM; Winkler et al., 2014) within numerical and Monte Carlo tolerances. The effect estimates of sites derived with our ComBat implementation are similar to neuroCombat (Fortin et al., 2018, 2017) within the margin of error. Simulations were used to assess how often each procedure made at least one rejection under complete null conditions and how well it localized the effects of known topology using synthetic fMRI data. Timing benchmarks were used to measure the cost of exact threshold integration in different anatomical parcellations and sample sizes. Analyses of the multi-site Autism Brain Imaging Data Exchange (ABIDE I) (Di Martino et al., 2014) and paired eyes-open and eyes-closed recordings (Liu et al., 2013; Medvedeva et al., 2026) illustrate site adjustment and within-participant contrasts, respectively.

## 2 Software Architecture and User Workflow

ConnInfPy separates connectivity preparation, statistical inference, and exploratory visualization into modular layers (Figure 1). It supports group-level analyses of connectivity matrices, including comparisons of independent groups or paired conditions, associations with continuous or categorical predictors adjusted for covariates, and multi-site studies. The visualization layer can also be used on its own with adjacency or *p*-value matrices computed elsewhere (Table 1). Each analysis involves three decisions: how to assemble a shared *n* × *N* × *N* matrix stack, which contrast, resampling scheme, and inferential unit suit the study design, and how to map the resulting detections onto anatomy without altering the underlying test. ConnInfPy accepts pre-processed four-dimensional fMRI volumes (such as fMRIPrep derivatives; Esteban et al., 2019), regional time series, or precomputed connectivity matrices (Section 3.2, Table 2). Correlation matrices are Fisher *r*-to-*z* transformed by default while recording transformation history to prevent double conversion, and optional motion quality control is computed on native connectivity without modifying inference. Because these correlations summarize whole-recording associations, testing task-related changes in connectivity requires a separate model of the task design.

**Table 1.** Examples of research questions, designs, and interpretations supported by ConnInfPy.

| **Research question** | **Design and method** | **Interpretation** |
|---|---|---|
| Which individual edges differ between two groups? | Two-group comparison with edge-wise max-statistic cor-rection. | Each tested edge receives a corrected *p*-value. |
| Do paired conditions differ in a connected subnetwork? | NBS on paired differences. | A corrected *p*-value applies to a component formed at the chosen threshold. |
| Where do paired conditions differ when connected sup-port is considered across thresholds? | TFNBS on paired differ-ences. | Each corrected *p*-value applies to an enhanced edge score that incorporates sup-port from connected edges across thresholds. |
| Do edges in a predefined functional-system block show an association on average? | cNBS with a GLM and pre-specified network labels. | Inference applies to the tested block. |
| Does a fragmented effect align with known functional blocks? | A GLM or two-group com-parison with NI-TFNBS or FBC-TFNBS and prespeci-fied network labels. | Each corrected *p*-value applies to an enhanced edge score weighted by its functional-block prior. |
| Which regions are repre-sented in a supported result? | Atlas annotation of the inferred result. | Anatomical summaries pre-serve the original inferential unit. |
| Which regions connect to a chosen ROI in an existing adjacency or *p*-value matrix? | Standalone *Visualize* workspace or conninfpy plot connectogram with ROI metadata. | Renders an interactive offline connectogram and tables without re-testing, preserv-ing user-declared correction and inferential unit. |

**Table 2.** Passing user datasets into ConnInfPy across the three analysis input formats in Figure 1A.

| **Input (Fig. 1A)** | **Python API** | **CLI (**init-manifest**)** | **Streamlit app** |
|---|---|---|---|
| Preprocessed 4D fMRIPrep volumes | conninfpy.load("manifest.yaml") (via generated manifest) | --data-dir /path/to/fmriprep --atlas atlas.nii.gz | Local mani-fest builder (fMRIPrep) |
| Regional time series (.csv, .tsv, .npy) | compute_connectivity(series) or conninfpy.load("manifest.yaml") | --data-dir /path/to/timeseries (auto-detected or --kind timeseries) | Local manifest builder (time series) |
| Precomputed matrices ((*n*, *N*, *N*)) | Pass NumPy array directly to analyze() or conninfpy.load("manifest.yaml") | --data-file /path/to/matrices.npy or --data-dir /path/to/matrices | Local path or direct .npy upload |

CLI entries pass the indicated flag to conninfpy init-manifest pointing to existing local data, together with --pheno and --out manifest.yaml. For standalone connectogram rendering from a single external binary or *p*-value matrix, see Listing 4 and Section 3.4.

**Fig. 1.**
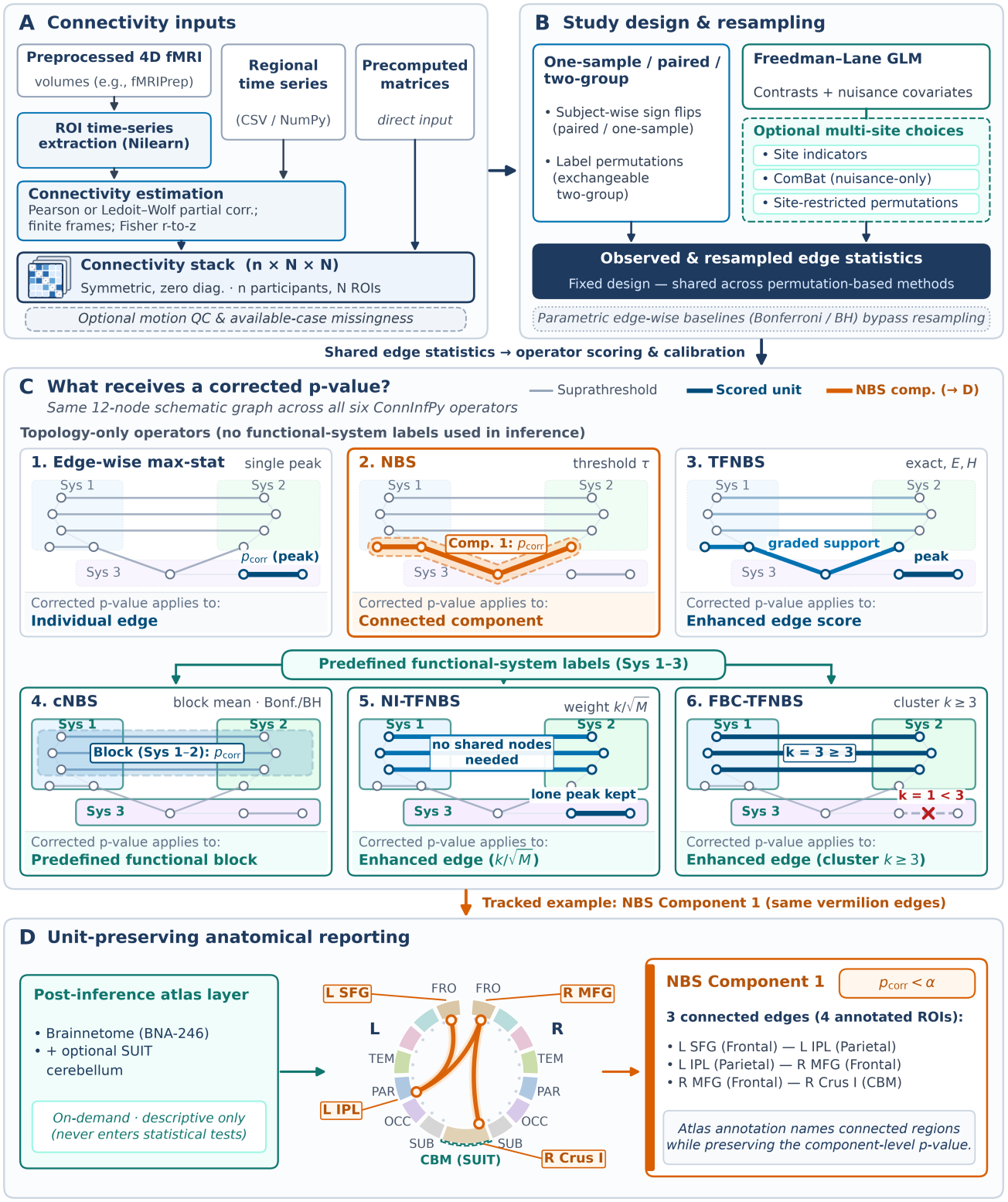
ConnInfPy workflow for evaluating permutation methods on shared observed and resampled edge statistics under a fixed design while preserving each method’s inferential unit in anatomical reports (unit-preserving reporting). (A) Preprocessed 4D fMRI volumes, regional time series, or precomputed matrices are assembled into an *n* × *N* × *N* connectivity stack (*n* participants, *N* ROIs), with optional motion quality control and available-case missingness handling. (B) The study design determines the edge-wise model, optional multi-site choices (site indicators, nuisance-only ComBat, and site-restricted permutations), and resampling scheme, generating shared observed and resampled edge statistics across permutation-based methods (while parametric Bonferroni and Benjamini–Hochberg baselines bypass resampling). (C) Panel C shows what receives a corrected *p*-value in each of six operators evaluated on the same schematic graph: an individual edge (edge-wise max-statistic), a connected component (NBS), an enhanced edge score (TFNBS), a predefined functional block (cNBS), or an enhanced edge score weighted by within-block support (NI-TFNBS and FBC-TFNBS), with predefined functional-system labels entering only the three block-based methods. (D) Post-inference atlas annotation with on-demand Human Brainnetome Atlas (BNA-246) and optional Spatially Unbiased Infratentorial Template (SUIT) cerebellar atlases maps the illustrated NBS component into a lobe-ordered connectogram, naming connected regions while preserving the single component-level corrected *p*-value. Externally computed binary adjacency or *p*-value matrices can also enter the standalone connectogram layer directly without running permutations.

The study design fixes both the statistical contrast and the resampling rule (Figure 1B). Paired comparisons use subject-wise sign flips on within-participant differences, whereas independent-group and GLM designs accommodate nuisance covariates and continuous or categorical predictors. Multi-site GLMs adjust for acquisition site through indicator covariates and restrict permutations within site. When nuisance covariates are supplied, the automatic setting also applies nuisance-only ComBat harmonization before the GLM; models with site indicators alone or ComBat alone can be fitted as sensitivity analyses. When parcel dropouts leave missing matrix entries, an optional available-case GLM fits each edge over its finite observations and reports per-edge sample sizes and degrees of freedom.

The chosen statistical operator determines the inferential unit (edge, connected component, or functional block), which is stored on the fitted result and carried into every table and figure (Figure 1C–D, Table 1). This creates a clear boundary between modeling choices and visualization choices. Supplying or changing predefined functional-system labels for cNBS, NI-TFNBS, or FBC-TFNBS alters which edges share support and therefore changes the statistical test. By contrast, post-inference choices—selecting an annotation atlas, switching region label modes, inspecting one direction of a two-sided map, adjusting a connectogram display threshold, or exporting static and interactive views—are purely descriptive and leave the fitted statistical map unchanged. Regional summaries of an NBS component thus retain its component-level corrected *p*-value rather than promoting constituent edges to independent findings.

The Python API, command-line interface (CLI), and Streamlit application invoke the same preparation, inference, and visualization routines (Section 3). In the guided application and CLI, researchers can enter either through end-to-end analysis (*Analyze*: data loading, design configuration, permutation testing, and results review) or directly through standalone visualization (*Visualize* or conninfpy plot connectogram) when an adjacency or *p*-value matrix has already been computed externally. Completed directional edge-level runs can be handed off directly to *Visualize* with their contrast, correction, and *α* provenance intact; direct edge-level handoff is blocked for component-level (NBS), block-level (cNBS), parameter-grid, and omnibus *F* outputs so an edge-indexed circle cannot misstate the inferential unit.

Exporting a completed fit saves a pickle-free result archive recording the design, preprocessing history, tested edge mask, and inferential unit alongside directional corrected *p*-value and coefficient maps. Researchers can therefore reopen saved results in Python, the CLI, or the application to regenerate tables, connectograms, coupling-class maps, BrainNet Viewer files, and methods summaries without repeating permutations.

## 3 Installation, Usage, and Core Functionality

### 3.1 Installation and first run

ConnInfPy is distributed under the MIT license for Python 3.12–3.14 on Linux, Windows, and Apple Silicon macOS. The core package provides the Python API and command line. The [app] extra adds the Streamlit application and signal extraction from volumetric images with Nilearn (Listing 1). Region metadata for the Schaefer 100-, 200-, and 400-parcel atlases (Schaefer et al., 2018) are included. Brainnetome and SUIT atlas files are obtained separately under their own terms. The ABIDE-mini dataset used below is available in the source repository.

**Listing 1** Installing ConnInfPy 1.1.1 and running the ABIDE-mini example from the source repository.

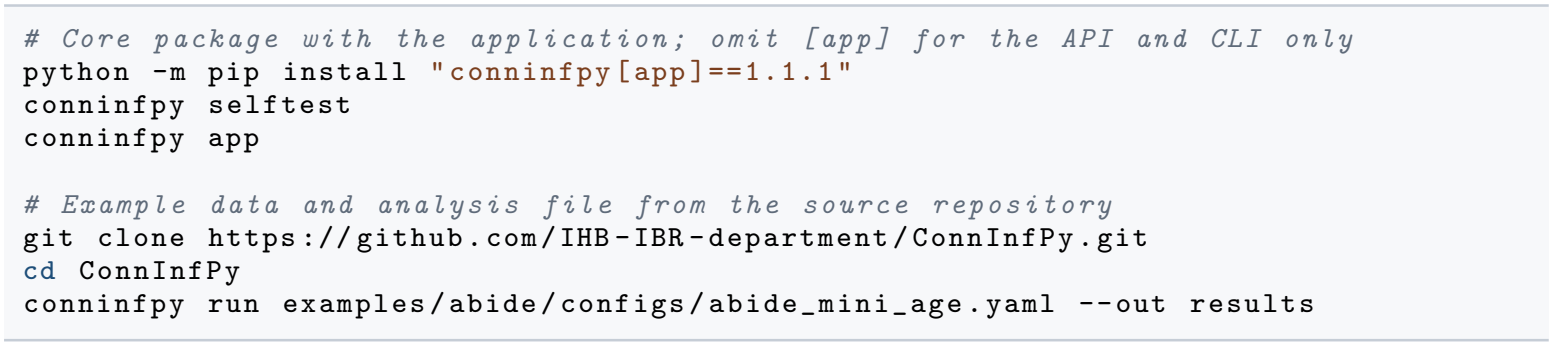

Platform-specific installation, file formats, and the full command and API references are documented at https://ihb-ibr-department.github.io/ConnInfPy/.

### 3.2 Using ConnInfPy

An analysis starts from fMRI volumes, regional time series, or precomputed matrices (Table 2). A dataset manifest can record the file paths, phenotype table, and atlas so that the same data are read identically by the Python API, command line, and application. In Python, a symmetric (*n, N, N*) array and aligned covariates can also be passed directly.

By default, connectivity is estimated as Pearson correlation without shrinkage. Partial correlation is available with Ledoit–Wolf regularization or Oracle Approximating Shrinkage. Correlations are converted to Fisher’s *z* once, and the conversion is recorded with the result.

Listing 2 tests the association between age and connectivity across five ABIDE-mini sites, adjusting for sex, framewise displacement, and site. ComBat preserves sex and motion but does not include age, the tested predictor. The GLM then includes site indicators, and rows are permuted within site. In this dataset, site explains about half of the variance in age (*R*^2^ = 0.50), and ConnInfPy reports this overlap. Site adjustment can therefore attenuate an age effect, and the listing illustrates the model specification rather than a finding about age. The final step annotates regions with the Brainnetome atlas. When signals were extracted from volumetric parcels, the parcel image should be annotated instead of spheres around centroids.

**Listing 2** ABIDE-mini age analysis with 5,000 permutations, export of edges meeting the 0.05 threshold, and a connectogram of the positive direction.

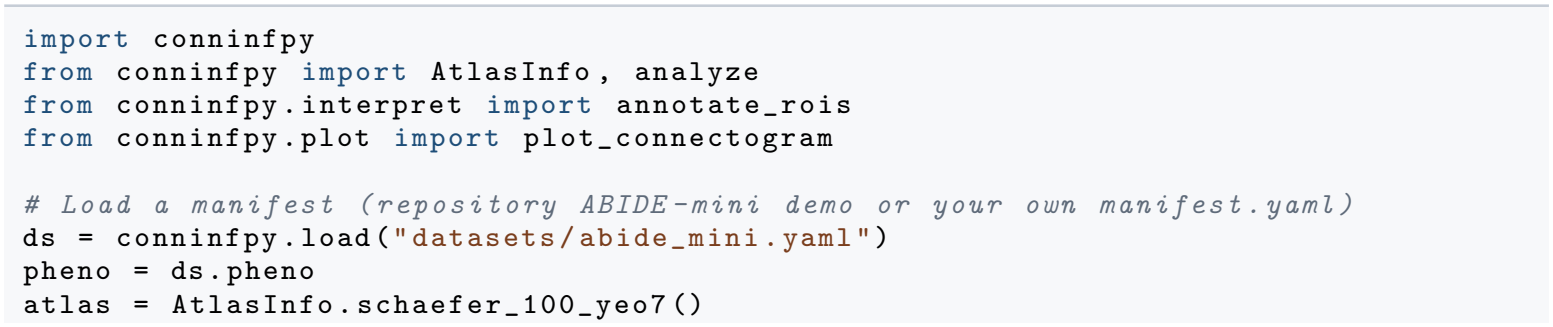
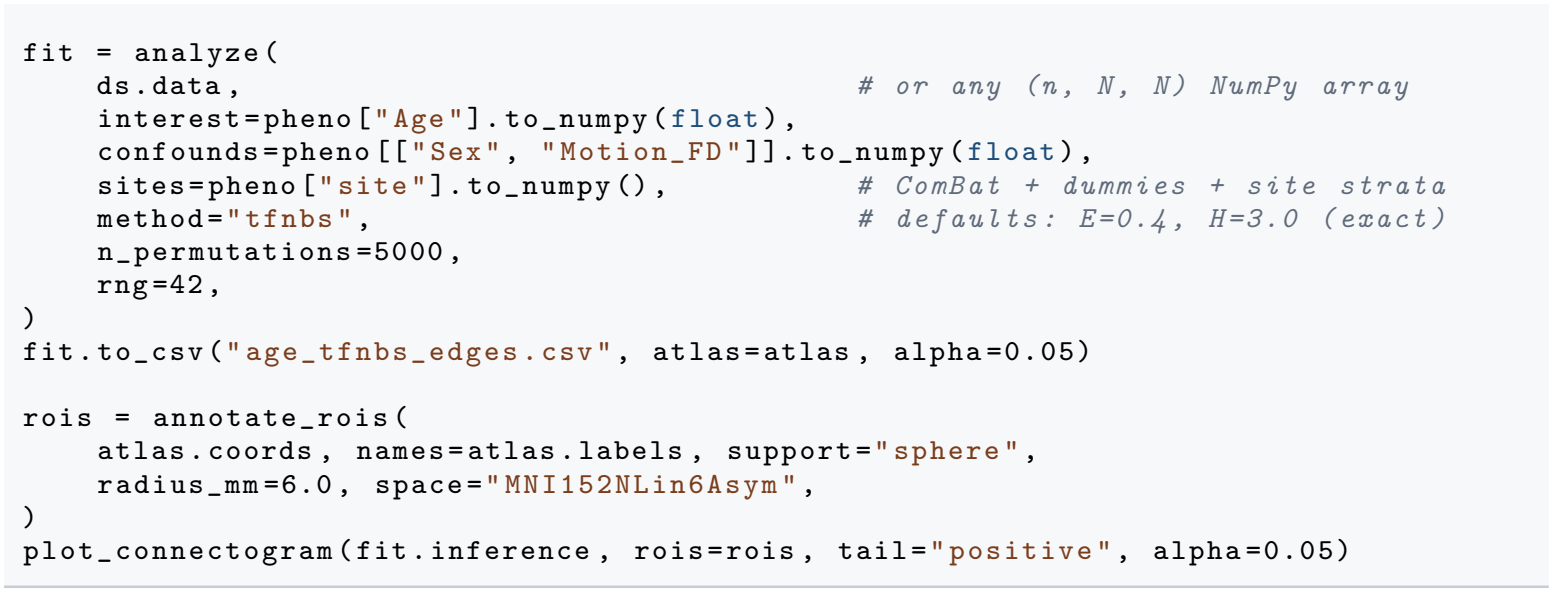

Listing 3 estimates connectivity from time series and compares eyes-closed with eyes-open recordings from the same participants. The order of participants and regions must match between conditions. In the resulting plot, color shows how fitted connectivity changes between conditions, and contours mark edges meeting the joint two-tailed threshold.

**Listing 3** Estimating connectivity from regional time series and testing eyes-closed minus eyes-open connectivity (EC - EO) with joint two-tailed TFNBS correction.

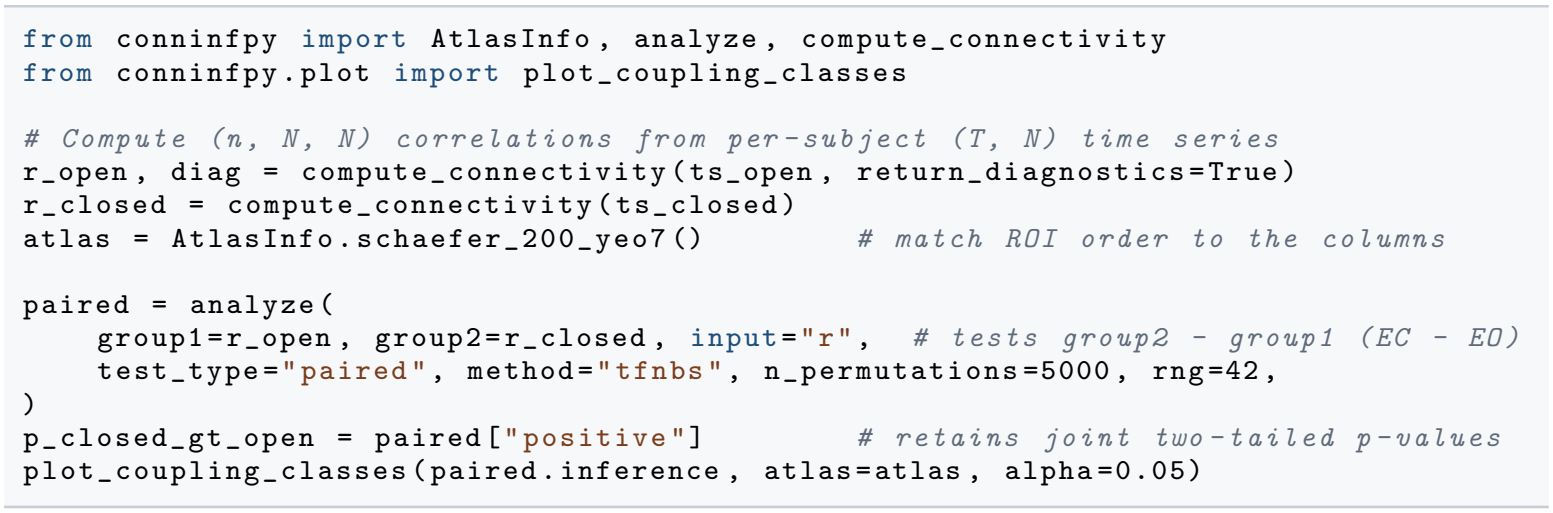

The same analyses can be specified in a configuration file and run from the command line, or assembled in the application, which guides users from data and design to results. Each completed run can be saved with its design, corrected *p*-values, and coefficient maps, so that tables and figures can be regenerated without new permutations. A connectogram can also be drawn directly from an external adjacency or *p*-value matrix (Listing 4).

**Listing 4** Drawing connectograms from externally computed matrices. The correction and inferential unit are declared by the user; no statistical test is run.

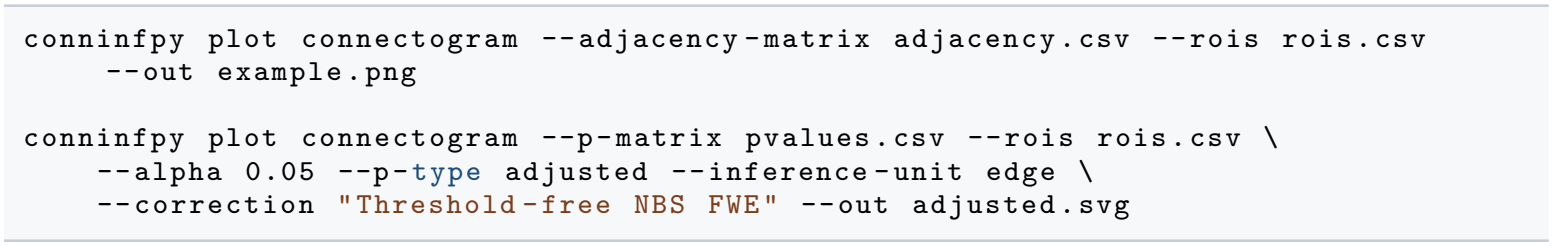

### 3.3 Statistical designs, operators, and defaults

#### Designs

ConnInfPy supports one-sample tests, independent two-sample tests (Welch’s *t* by default), paired comparisons of two conditions, and edge-wise GLMs with *t, β*, and omnibus *F* contrasts (Figure 1B). Paired models analyze within-participant differences (*z*_2_ − *z*_1_). Covariates that vary between conditions enter as differences, and participant-level predictors can test whether the condition difference varies across participants. The main workflow covers at most two repeated measurements. A balanced within-participant factor with three or more sessions can be tested through the lower-level GLM interface with a user-specified design; other longitudinal designs are not supported.

#### Site adjustment and motion

When site labels are supplied to a GLM, the automatic setting adds site indicators and permutes rows within site. If nuisance covariates are also present, parametric empirical-Bayes ComBat (Fortin et al., 2018, 2017; Johnson et al., 2007; Yu et al., 2018) is applied first. It preserves the nuisance covariates and excludes the tested predictor. Models with site indicators alone or ComBat alone are available for comparison. When site and the tested predictor are strongly associated, adjustment can attenuate the association or make it inestimable, and permutation within site does not guarantee exchangeability of the adjusted residuals. Optional motion diagnostics report the correlation of each edge with framewise displacement and its dependence on interregional distance (Power et al., 2014; Satterthwaite et al., 2013). They do not alter the fitted model.

#### Missing edges

Missing values raise an error by default. An available-case GLM can instead fit each edge to the participants with finite observations and report its sample size and residual degrees of freedom. This assumes that, given the design, missingness is unrelated to the unobserved connectivity. Because joint calibration of the maximum statistic has not been established when the set of participants differs across edges, these results are flagged as exploratory (Appendix A).

#### Operators and inferential units

The operator determines what receives a corrected *p*-value (Figure 1C, Table 3). Edge-wise max-statistic correction tests individual edges and suits focal, strong effects. NBS (Zalesky et al., 2010) tests connected components at a chosen threshold. TFNBS (Baggio et al., 2018; Smith & Nichols, 2009) returns a *p*-value for each enhanced edge score and avoids a single threshold, but depends on the exponents *E* and *H*. The defaults (0.4, 3.0) follow Hao et al. (2024). ConnInfPy integrates the score exactly between successive edge weights instead of using a threshold grid. cNBS (Noble & Scheinost, 2020) tests the mean signed statistic of each predefined functional block. NI-TFNBS and FBC-TFNBS use the same block partition to enhance individual edges: NI-TFNBS scales support by block size, and FBC-TFNBS requires at least three suprathreshold edges in the block. For all three block-based methods, the partition is part of the test and should be fixed before the analysis.

**Table 3.**
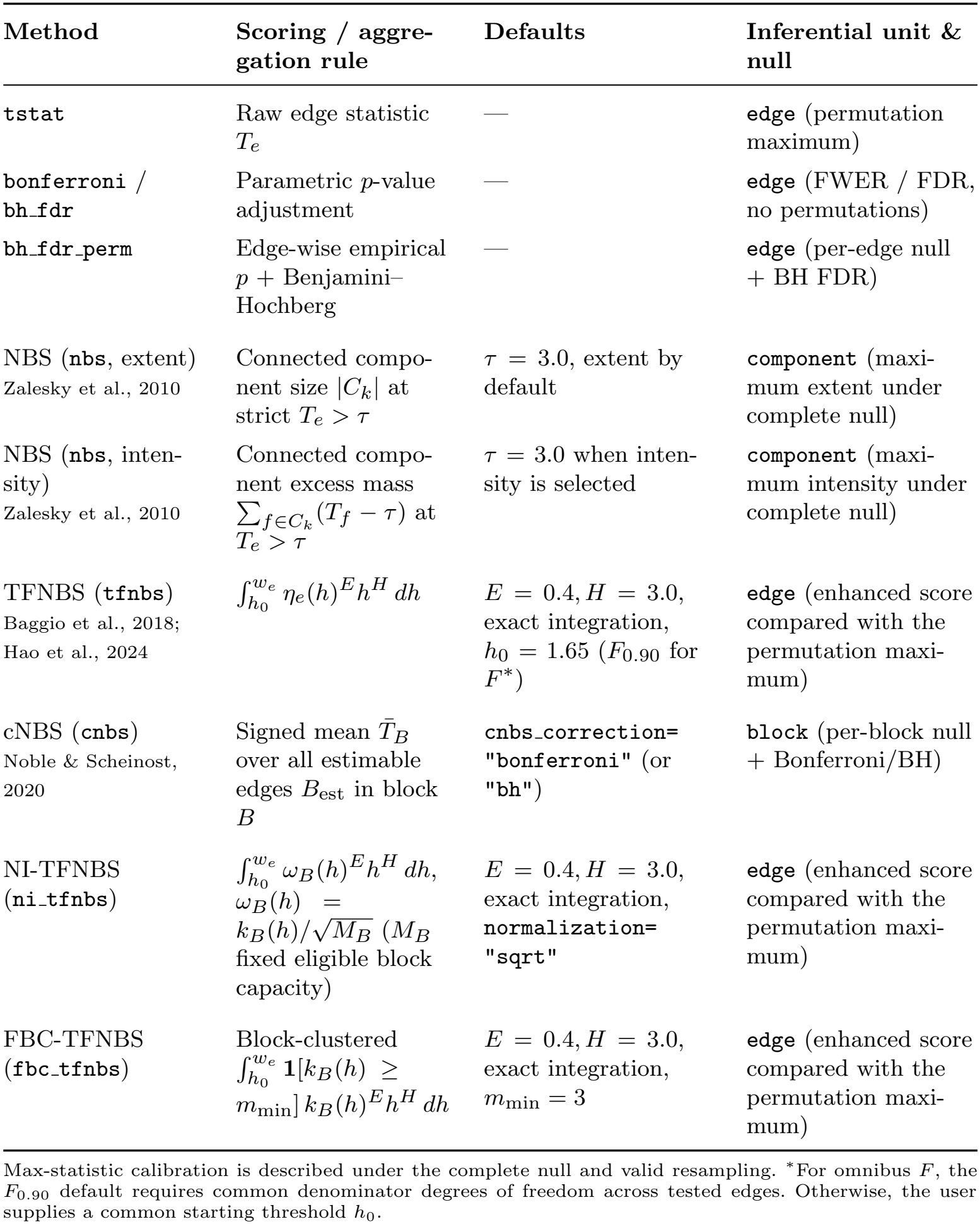
Statistical methods and multiple-comparison correction procedures in ConnInfPy.

| **Method** | **Scoring / aggre-gation rule** | **Defaults** | **Inferential unit & null** |
|---|---|---|---|
| tstat | Raw edge statistic *T<sub>e</sub>* | — | edge (permutation maximum) |
| bonferroni / bh_fdr | Parametric *p*-value adjustment | — | edge (FWER / FDR, no permutations) |
| bh_fdr_perm | Edge-wise empirical *p* + Benjamini–Hochberg | — | edge (per-edge null + BH FDR) |
| NBS (nbs, extent)<br>Zalesky et al., 2010 | Connected compo-nent size \|*C<sub>k</sub>*\| at strict *T<sub>e</sub>* > *τ* | *τ* = 3.0, extent by default | component (maxi-mum extent under complete null) |
| NBS (nbs, inten-sity)<br>Zalesky et al., 2010 | Connected compo-nent excess mass $\sum_{f \in C_k}(T_f - \tau)$ at *T<sub>e</sub>* > *τ* | *τ* = 3.0 when inten-sity is selected | component (maxi-mum intensity under complete null) |
| TFNBS (tfnbs)<br>Baggio et al., 2018; Hao et al., 2024 | $\int_{h_0}^{w_e} \eta_e(h)^E h^H \, dh$ | *E* = 0.4, *H* = 3.0, exact integration, *h*<sub>0</sub> = 1.65 (*F*<sub>0.90</sub> for *F*<sup>\*</sup>) | edge (enhanced score compared with the permutation maxi-mum) |
| cNBS (cnbs)<br>Noble & Scheinost, 2020 | Signed mean $\bar{T}_B$ over all estimable edges *B*<sub>est</sub> in block *B* | cnbs_correction="bonferroni" (or "bh") | block (per-block null + Bonferroni/BH) |
| NI-TFNBS (ni_tfnbs) | $\int_{h_0}^{w_e} \omega_B(h)^E h^H \, dh$, $\omega_B(h) = k_B(h)/\sqrt{M_B}$ (*M<sub>B</sub>* fixed eligible block capacity) | *E* = 0.4, *H* = 3.0, exact integration, normalization="sqrt" | edge (enhanced score compared with the permutation maxi-mum) |
| FBC-TFNBS (fbc_tfnbs) | Block-clustered $\int_{h_0}^{w_e} \mathbf{1}[k_B(h) \geq m_{\min}] \, k_B(h)^E h^H \, dh$ | *E* = 0.4, *H* = 3.0, exact integration, *m*<sub>min</sub> = 3 | edge (enhanced score compared with the permutation maxi-mum) |

Max-statistic calibration is described under the complete null and valid resampling. <sup>\*</sup>For omnibus *F*, the *F*<sub>0.90</sub> default requires common denominator degrees of freedom across tested edges. Otherwise, the user supplies a common starting threshold *h*<sub>0</sub>.

#### Resampling and error control

One-sample and paired tests without covariates flip one sign per participant, which assumes symmetrically distributed differences under the null. Two-sample tests permute group labels, within strata when supplied. Welch’s *t* does not by itself ensure exchangeability when group distributions differ. GLMs use Freedman–Lane residual permutation (Anderson & Legendre, 1999; Freedman & Lane, 1983; Winkler et al., 2014), which is approximate in finite samples. Empirical *p*-values use the +1 estimator (Phipson & Smyth, 2010) (Appendix A, Eq. (9)).

By default, positive and negative effects are calibrated against one joint two-tailed maximum. If the two directions are calibrated separately and both are interpreted, each requires *α/*2; a single direction can be tested when it is specified in advance. Max-statistic correction controls the family-wise error rate (FWER) under the complete null with valid resampling. Control under partial nulls requires additional assumptions (Nichols & Holmes, 2002). cNBS compares each block with its own null distribution and adjusts across blocks by Bonferroni (default) or Benjamini–Hochberg. For one-sample, two-sample, and paired designs without covariates, edges can also be corrected by parametric Bonferroni or by Benjamini–Hochberg applied to parametric or permutation *p*-values. These options are not available for GLMs. Bonferroni correction controls FWER when the marginal *p*-values are valid. Benjamini–Hochberg correction targets the false discovery rate under independence or suitable positive dependence (Benjamini & Hochberg, 1995; Genovese et al., 2002). Generalized Pareto and gamma approximations of the permutation tail are optional and exploratory, because their FWER and power have not been established.

### 3.4 Visualization, anatomical annotation, and reporting

Reports describe a fitted result and add no hypothesis tests (Figure 1D). For NBS and cNBS, tables list each supported component or block with its corrected *p*-value. Region and network summaries count detected edges alongside the number of edges tested.

#### Connectograms

Static connectograms arrange regions by hemisphere and lobe for publication. Interactive connectograms are self-contained HTML files in which readers can search for a region, inspect its neighbors, and filter by lobe or network. Both state the inferential unit, and static figures report how many regions were placed and what share of detected edges is drawn. An interactive display threshold filters the drawing and does not recalibrate the test. For external matrices, regions can be identified by their original labels without an atlas download, or by coordinates, masks, or a parcellation image in a declared MNI space.

#### Anatomical annotation

Regions defined by spheres, parcel images, or point coordinates can be projected onto the 246 regions of the Human Brainnetome Atlas (Fan et al., 2016). A region with less than 50% overlap with labeled tissue is marked unassigned. Otherwise, it receives the finest label (subregion, gyrus, or lobe) that accounts for at least 50% of the labeled overlap, or mixed if none does. We assume that the atlas volume is aligned to the FSL MNI152 template (MNI152NLin6Asym), because its header does not name a template. Coordinates in other MNI variants, including the fMRIPrep default MNI152NLin2009cAsym (Esteban et al., 2019), are flagged as approximate. The optional SUIT atlas (Buckner et al., 2011; Diedrichsen et al., 2009) adds cerebellar regions, with Brainnetome labels taking priority where the two overlap (Appendix A). Annotated regions can also be linked to BrainMap task profiles (Laird et al., 2011, 2005) and to population tractography, which underestimates long association and lateral callosal tracts (Fan et al., 2016). Neither resource covers the cerebellar regions.

#### Direction of coupling

A positive group difference can reflect stronger positive coupling, weaker anticorrelation, or a change of sign. The coupling-class summary compares fitted connectivity between two design profiles, expressed as correlations, and classifies each edge accordingly (Figures 6C and 7C). The classes are descriptive. They depend on preprocessing, and global signal regression in particular shifts correlations toward negative values. For matrices with native Brainnetome identifiers, homologous interhemispheric pairs are highlighted.

Results can also be exported to BrainNet Viewer for three-dimensional rendering. A leave-one-out summary shows how strongly each participant influences the estimates on selected edges, without repeating the test.

## 4 Validation and Benchmarking

We verified ConnInfPy against three reference implementations, evaluated complete-null calibration, planted-effect recovery, and runtime scaling, and demonstrated multisite and paired empirical workflows (Figure 1A–D).

### 4.1 Cross-implementation verification

On the MATLAB NBS v1.2 schizophrenia dataset (Zalesky et al., 2010) (12 patients, 15 controls, 74 Automated Anatomical Labeling (AAL) regions, one-sided controls-greater-than-patients contrast, Student’s *t, T*_*e*_ *>* 3.1), an automated package test recovered the same 40-edge, 29-region component. Edge *t*-statistics agreed with MATLAB within 10^−9^ on both the GLM and equal-variance two-sample paths. Component extent *p*-values (both paths) and excess-mass intensity 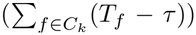 *p*-values (GLM path) agreed within an absolute difference of 0.02 (2,000 ConnInfPy versus 5,000 MATLAB permutations).

Against PALM alpha119 (Winkler et al., 2014) in MATLAB R2025a, ConnInfPy reproduced max-statistic permutation inference across five synthetic designs (5,000 permutations each). The designs covered a two-sample Freedman–Lane GLM (with and without a non-orthogonal continuous nuisance covariate), paired sign-flipping (-ise), a site-stratified two-sample GLM (strata versus -eb -within), and a bidirectional two-sample GLM testing default joint two-tailed calibration (two_tailed=True) against PALM -twotail. Observed edge *t*-statistics were checked directly in three designs: two-sample GLM, paired, and continuous-nuisance GLM (using ordinary least squares [OLS] in the GLM designs and one-sample paired *t* on condition differences). They matched PALM within the 1.5 × 10^−3^ text-output tolerance (maximum absolute difference ≤ 5 × 10^−5^). Corrected *p*-values were compared across all five designs, correlating at *r >* 0.99 across edges in every design and meeting Monte Carlo tolerances (≤ 0.025 unstratified, ≤ 0.07 stratified). Under one-sided calibration (two_tailed=False), observed maximum absolute *p*-value differences were 0.005 (two-sample), 0.012 (nuisance GLM), 0.010 (paired, all *r >* 0.999), and 0.040 (stratified, *r* = 0.997). Under joint two-tailed calibration against -twotail, minimum-tail *p*-values (the smaller of the two directional joint-calibrated *p*-values per edge, corresponding to PALM’s -twotail output) agreed within 0.017 (observed 0.0162, *r >* 0.999). In both one-sided and two-tailed two-sample designs, threshold counts at *p* ≤ 0.05, 0.10, and 0.20 matched PALM.

Against neuroCombat v0.2.12 (Fortin et al., 2018, 2017), combat_harmonize agreed closely on synthetic two-site data under the canonical Fortin parameterization, with and without a preserved continuous covariate. Without empirical Bayes, adjusted matrices agreed within 10^−12^ without preserved covariates (observed 6.7 × 10^−16^) and within 10^−7^ with a preserved covariate (1.2 × 10^−8^, reflecting different least-squares solvers). Squared site scale estimates matched neuroCombat within 10^−12^ (1.1 × 10^−15^), and the preserved-covariate coefficient matched canonical OLS within 10^−12^. With parametric empirical Bayes enabled (fixed-point iteration stopping tolerance 10^−4^), posterior site locations agreed within 10^−10^ (6.7 × 10^−16^). Adjusted matrices met the 10^−4^ absolute and relative comparison tolerance (observed 1.1 × 10^−8^ with and 4.4 × 10^−16^ without a preserved covariate). Both packages reduced between-site variance to 0.0023 of its initial level (difference 1.6 × 10^−9^).

### 4.2 Complete-null FWER calibration

Under the complete null, no two-sample method showed a statistically significant excess over *α* = 0.05 across *n* ∈ {10, 30, 50, 100} per group (Figure 2A). Each of *n*_null_ = 1,000 synthetic datasets sampled *T* = 30 Gaussian time points per subject from a 60-node, four-module base correlation matrix (0.3 within-module, 0.05 between-module). Before sampling, off-diagonal base entries were perturbed by i.i.d. *N* (0, 0.05^2^) noise, symmetrized by averaging transposes, clipped to [−0.95, 0.95], and projected to positive definiteness at *ε* = 10^−6^, with 1,000 permutations per dataset. Eleven variants were evaluated under separate per-tail calibration (*α* = 0.05 per tail, rather than the default joint two-tailed calibration): tstat, NBS extent and intensity (*τ* = 2.0, 3.0), exact tfnbs, ni_tfnbs, and fbc_tfnbs ((*E, H*) = (0.4, 3.0)), cnbs, bonferroni, and bh_fdr. For the larger directional rejection rate (max-tail), the simultaneous 95% lower confidence bound (from 97.5% Clopper–Pearson intervals per tail) remained at or below 0.05 in every cell, with point estimates spanning 0.051–0.058 for ni_tfnbs and 0.045–0.060 for fbc_tfnbs. For bh_fdr, under the complete null and its dependence assumptions, the false discovery rate equals the probability of at least one rejection within a tested family, so the nominal *α* = 0.05 level also bounds that per-tail rejection probability.

**Fig. 2.**
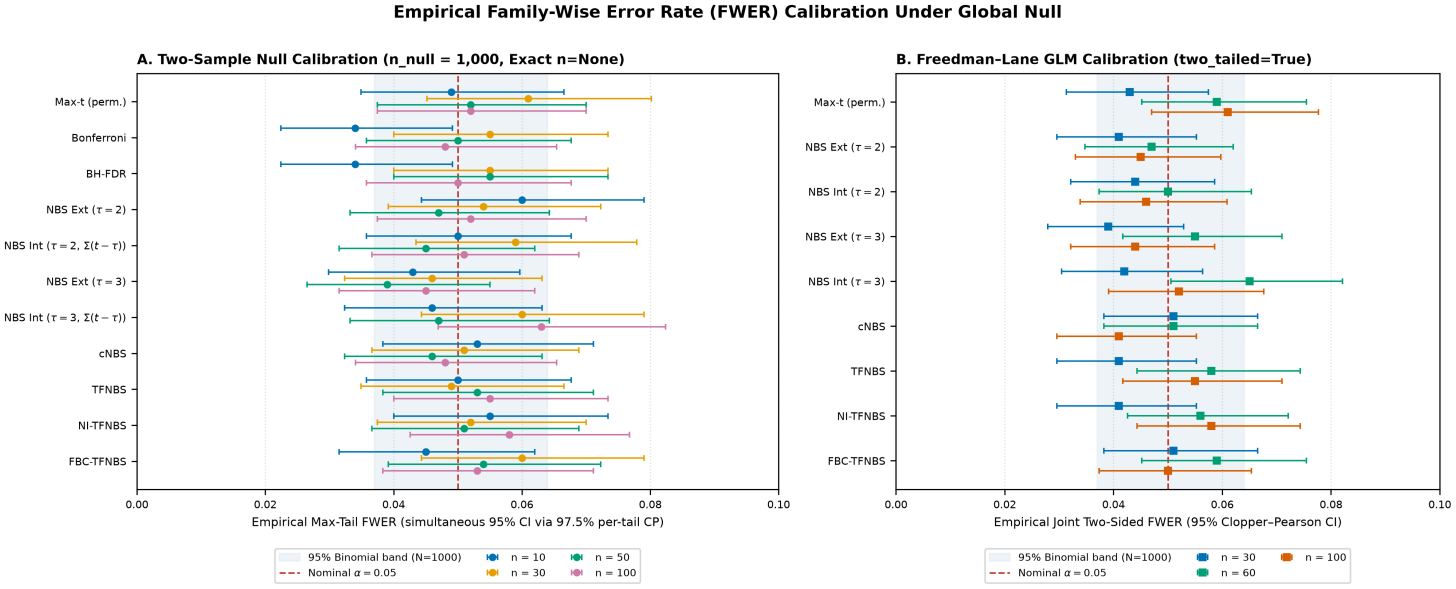
Complete-null rejection rates under two calibration schemes at *α* = 0.05 (*n*_null_ = 1,000 datasets, *N* = 60 nodes, *T* = 30 time points, 1,000 permutations). Shaded bands mark the central 95% binomial range around 0.05 for 1,000 datasets. (A) Larger directional rejection rate (max-tail) under separate per-tail calibration (*α* = 0.05 per tail, not a joint two-tailed FWER estimate) across 11 two-sample variants (exact integration for TFNBS-family operators) and *n* ∈ {10, 30, 50, 100} per group, with simultaneous 95% bounds from 97.5% Clopper–Pearson intervals per tail. (B) Joint two-tailed FWER (two_tailed=True) for Freedman–Lane GLM across 9 methods and *n* ∈ {30, 60, 100} total participants (27,000 evaluations across 3,000 null datasets, smallest Bonferroni-adjusted *p* = 0.560), with 95% Clopper–Pearson intervals for a rejection in either tail.

Under the default joint two-tailed Freedman–Lane GLM (two_tailed=True), no cell exceeded *α* = 0.05 significantly after Bonferroni adjustment across 27 method-by-sample-size cells (smallest adjusted *p* = 0.560, Figure 2B). The benchmark generated null Fisher-*z* matrices from the same 60-node, *T* = 30 base generator with zero planted coefficient for the tested predictor. Let *x* = *Z*(*ϵ*_*x*_) and *u* = *Z*(*ϵ*_*u*_) denote independent sample-standardized Gaussian vectors. The nuisance confound was formed as 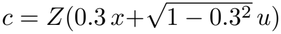 and added to the outcome as *Y* ← *Y* +0.15 *c M*_between_ on the Fisher-*z* scale, where *M*_between_ is the between-modules dense mask. It spanned 27,000 evaluations across 3,000 null datasets (9 permutation methods × *n* ∈ {30, 60, 100} participants × 1,000 shared-seed realizations, 1,000 permutations). Counting a rejection in either tail once, joint two-tailed FWER ranged from 0.039 (NBS extent, *τ* = 3.0, *n* = 30) to 0.065 (NBS intensity, *τ* = 3.0, *n* = 60, 95% CI [0.0505, 0.0821], one-sided binomial *p* = 0.021). The other 26 intervals covered 0.05, and the maximum directional rate was 0.039. These benchmarks test complete-null calibration and do not establish strong edge-level FWER control under partial nulls (Sections 1 and 5).

### 4.3 Recovery of planted effects and operator sensitivity

We planted effects in ten topologies across four modules of the 60-node network (Supplementary Figure S4) at Δ*r* ∈ {0.075, 0.125, 0.25} (100 repeats, *n* = 30 per group, *T* = 30 Gaussian time points, 1,000 permutations, seed=42). Five topologies were block-aligned (within-module dense, between-modules dense, core–periphery gradient, fragmented within-module, and partial bipartite) and five spanned connected or scattered cross-block structures (hub, rich-club, chain, cross-block chain, and scattered cross-block). For nonzero effects, we added each edge’s signed mask weight multiplied by (Δ*r* + *ε*_*ij*_) to the modular base correlation matrix, where *ε*_*ij*_ averaged two independent *N* (0, 0.05^2^) draws per undirected pair (pairwise SD 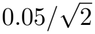). Non-positive-definite matrices were repaired by eigenvalue clipping (*ε* = 10^−6^) and unit-diagonal rescaling, followed by one-sided (positive-tail) inference on Fisher-*z* matrices.

For each repeat, detections at corrected *p* ≤ 0.05 were scored against the planted mask after projecting supported NBS components and cNBS blocks onto their constituent upper-triangular edges. True-positive rate (TPR) measured the fraction of planted edges recovered. False-discovery proportion (FDP) was FP*/*(TP + FP) (0 when no edges were detected) computed over the scored edges and averaged across 100 repeats. Unplanted edges shifted by more than 0.01 during positive-definite repair were excluded from the false-positive set and denominator. At Δ*r* = 0.125 (Figure 3), exclusions were 0.0 on nine topologies and 0.06 edges/repeat on hub. At Δ*r* = 0.25, exclusions rose on four topologies, reaching 175.44 edges/repeat on partial bipartite. On that topology, exact tfnbs mean FDP was 0.0188 under the exclusion rule versus 0.0251 when detections on shifted edges counted as false localizations.

**Fig. 3.**
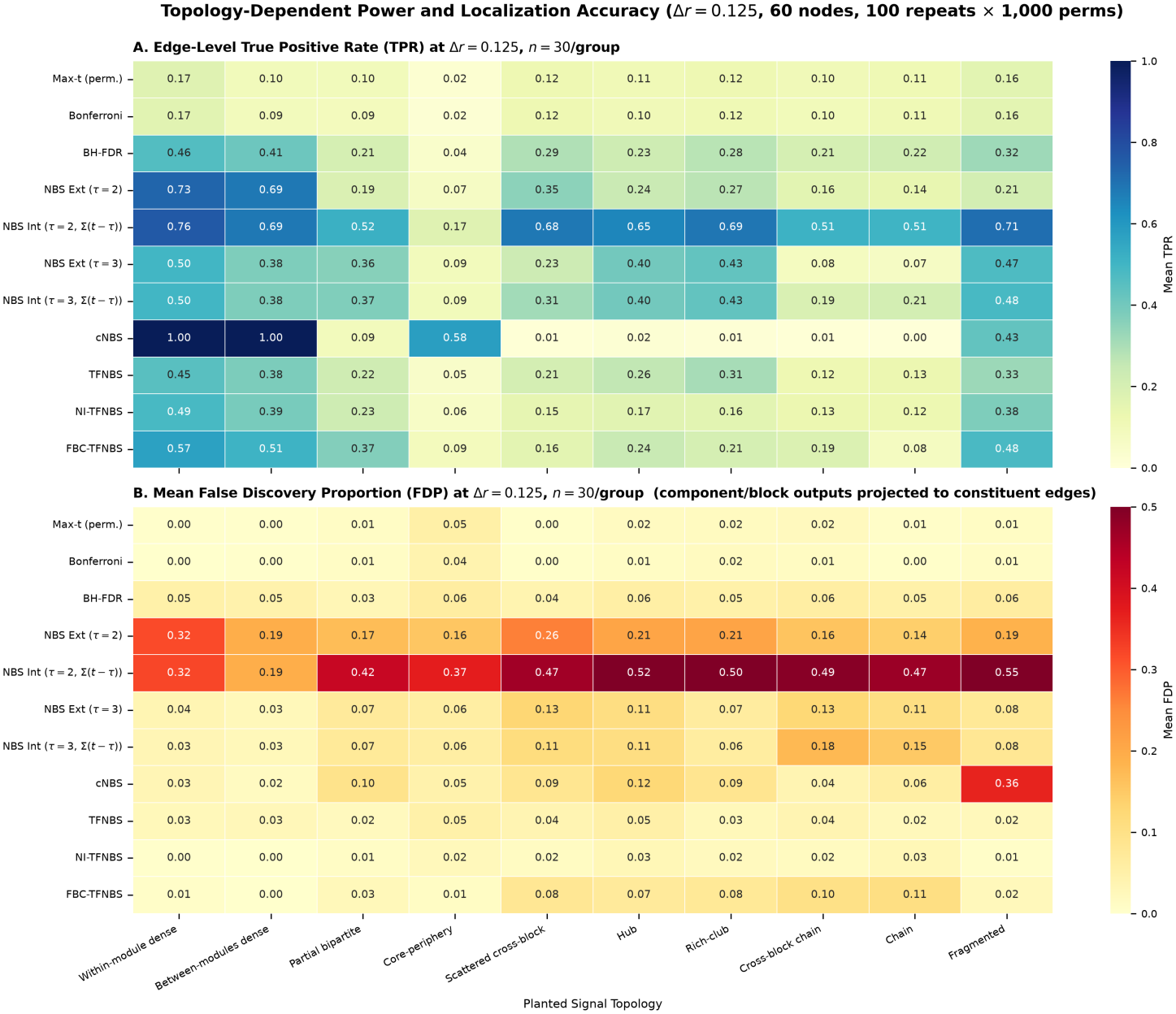
Recovery of planted edges (A, top) and mean projected-edge FDP outside the planted set (B, bottom) at Δ*r* = 0.125 and *n* = 30 per group (100 repeats, *T* = 30, 1,000 permutations). Supported NBS components and cNBS blocks are projected onto constituent edges for scoring. Results use MATLAB-aligned NBS-intensity (∑ (*t* − *τ*)) and exact analytic integration with *h*_0_ = 1.65 for tfnbs, ni_tfnbs, and fbc_tfnbs; row labels abbreviate the code names in Table 3 (e.g., Max-t (perm.) for tstat, NBS Ext/Int for nbs). Panels A and B use separate color scales. Panel B color intensity saturates at 0.50, and cells exceeding 0.50 (0.52 and 0.55) are printed numerically.

No single operator dominated every topology at Δ*r* = 0.125 (Figure 3). Edge-wise FWER baselines (tstat, bonferroni) recovered 0.02–0.17 of planted edges (maximum tstat FDP 0.054 on core–periphery), and parametric bh_fdr raised TPR to 0.04–0.46 at FDP 0.03–0.06. Block-level cnbs recovered all planted edges (TPR 1.00) on dense block topologies and 0.58 on core–periphery, but dropped to 0.00–0.02 on connected and cross-block structures. Because cnbs projects one block-level *p*-value onto all member edges, partial block effects raised projected-edge FDP to 0.36 on fragmented within-module (Δ*r* = 0.125) and to 0.177 averaged across all ten topologies at Δ*r* = 0.25.

At Δ*r* = 0.125, fbc_tfnbs recovered the largest fraction of planted edges among the three TFNBS variants on fragmented within-module effects. On hub and rich-club topologies, graph-based NBS at *τ* = 3.0 recovered more planted edges than the TFNBS variants. Empirical block-prior fbc_tfnbs recovered 0.48 on fragmented within-module (FDP 0.02), 0.57 on within-module dense (0.01), and 0.51 on between-modules dense (*<* 0.001). Across all ten topologies at Δ*r* = 0.125, mean FDP spanned *<* 0.001–0.030 for ni_tfnbs, 0.021–0.052 for exact tfnbs, and *<* 0.001–0.106 for fbc_tfnbs. At Δ*r* = 0.25, exact ni_tfnbs and fbc_tfnbs averaged 0.808 and 0.842 TPR at 0.005 and 0.022 mean FDP. On hub and rich-club topologies (Δ*r* = 0.125), graph-based NBS at *τ* = 3.0 reached 0.40 and 0.43 TPR (FDP 0.06–0.11), and exact tfnbs reached 0.26 and 0.31, outperforming ni_tfnbs (0.17, 0.16) and fbc_tfnbs

Aligning NBS-intensity with MATLAB NBS v1.2 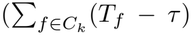 versus unweighted ∑*T*_*f*_, Table 3) changed complete-null max-tail rates by at most 0.007 across the eight null cells. These cells spanned two thresholds (*τ* ∈ {2.0, 3.0}) × four sample sizes (*n* ∈ {10, 30, 50, 100}). Its binomial Bonferroni *p* = 1.0 tests calibration against *α* = 0.05 rather than equivalence. On planted effects at the permissive threshold *τ* = 2.0, however, excess-mass scoring increased both TPR (0.394 to 0.589 at Δ*r* = 0.125) and projected-edge FDP (0.271 to 0.432, Table 4). Under ∑ (*t* − *τ*) at *τ* = 2.0, ten-topology mean FDP was 0.249 (Δ*r* = 0.075), 0.432 (0.125), and 0.429 (0.25), reaching 0.568 (cross-block chain) and 0.553 (chain) at Δ*r* = 0.25 as components bridged across modules. At default *τ* = 3.0 and Δ*r* = 0.25, mean FDP stayed at 0.049 with 0.878 mean TPR.

**Table 4.** Comparison of NBS-intensity under unweighted ∑*t* and MATLAB-aligned ∑ (*t* − *τ*) across 10 planted topologies (*N* = 60, *n* = 30 per group, *T* = 30, 100 repeats). Entries report mean ± sample SD across the 10 topology-specific means.

| **Method** | Δ*r* | **TPR (**∑ *t***)** | **TPR (**∑(*t* − *τ*)**)** | **FDP (**∑ *t***)** | **FDP (**∑(*t* − *τ*)**)** |
|---|---|---|---|---|---|
| nbs_intensity_2.0 | 0.075 | 0.136 ± 0.114 | 0.176 ± 0.113 | 0.181 ± 0.082 | 0.249 ± 0.070 |
| nbs_intensity_2.0 | 0.125 | 0.394 ± 0.214 | 0.589 ± 0.172 | 0.271 ± 0.064 | 0.432 ± 0.109 |
| nbs_intensity_2.0 | 0.25 | 0.905 ± 0.156 | 0.941 ± 0.154 | 0.419 ± 0.129 | 0.429 ± 0.135 |
| nbs_intensity_3.0 | 0.075 | 0.075 ± 0.057 | 0.083 ± 0.054 | 0.096 ± 0.025 | 0.102 ± 0.025 |
| nbs_intensity_3.0 | 0.125 | 0.312 ± 0.161 | 0.338 ± 0.133 | 0.087 ± 0.042 | 0.089 ± 0.049 |
| nbs_intensity_3.0 | 0.25 | 0.873 ± 0.212 | 0.878 ± 0.214 | 0.049 ± 0.026 | 0.049 ± 0.026 |

We ran a 176-cell (*E, H*) sensitivity sweep on the legacy 10-point fixed threshold grid (n=10; Δ*r* = 0.125 shown in Supplementary Figure S5). Ten-topology mean FDP remained ≤ 0.05 in 91 cells at Δ*r* = 0.125 and 95 cells at Δ*r* = 0.25 (from the same fixed-grid sweep, not shown), including the literature-derived default (0.4, 3.0) (Hao et al., 2024) (0.028 and 0.019). On the same 10-point grid across four topologies (hub, rich-club, chain, and between-modules dense), switching ni_tfnbs block-capacity normalization among 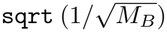, linear (1*/M*_*B*_), and none (1) shifted mean TPR by at most 0.02, with maximum mean FDP at 0.022. Because the three scalings behaved similarly, sqrt remains a heuristic default rather than an analytical optimum.

### 4.4 Computational scaling

Evaluating TFNBS analytically across all unique edge weights above *h*_0_ via a single descending union–find sweep added modest overhead over single-threshold nbs (*τ* = 2.0, extent). Across parcellation sizes from 60 to 400 regions, two-sample tfnbs took 1.07× to 1.20× the per-permutation time of nbs (Table 5, Figure 4). This 100-permutation scaling sweep ran on an Apple M5 Pro (18 cores, 24 GB RAM, macOS 26.7.3, serial single-threaded BLAS and Numba). At *N* = 400 regions (79,800 edges), mean wall time was 0.58 s for exact two-sample tfnbs (1.12× single-threshold nbs) and 0.72 s for single-predictor exact glm_tfnbs. Each setting ran 3 untimed warm-up permutations and timed the inference call across 100 permutations over three repeats (dividing wall time by 100) on within-module dense data. Sample sizes were *n* = 30/group for two-sample nbs and tfnbs, and *n* = 30 total without nuisance covariates for glm_tfnbs. Repeat SD remained ≤ 0.0065 s overall and ≤ 0.0041 s at *N* = 400.

**Table 5.** Mean permutation runtime (ms per permutation over three repeats, excluding 3 warm-up permutations, repeat SD ≤ 0.065 ms/perm) across four parcellation sizes on Apple M5 Pro (18 cores, 24 GB RAM, serial single-threaded execution, two_tailed=True, nbs extent at *τ* = 2.0; *n* = 30/group for two-sample nbs and tfnbs, *n* = 30 total without nuisance covariates for glm_tfnbs). The final column gives the ratio of exact two-sample tfnbs to single-threshold nbs.

| *N* | **Edges (***M***)** | nbs (*τ*=2.0) | tfnbs (exact) | glm_tfnbs (exact) | **TFNBS / NBS** |
|---|---|---|---|---|---|
| 60 | 1,770 | 0.169 | 0.180 | 0.200 | 1.07× |
| 100 | 4,950 | 0.346 | 0.416 | 0.472 | 1.20× |
| 200 | 19,900 | 1.221 | 1.354 | 2.000 | 1.11× |
| 400 | 79,800 | 5.115 | 5.750 | 7.219 | 1.12× |

**Fig. 4.**
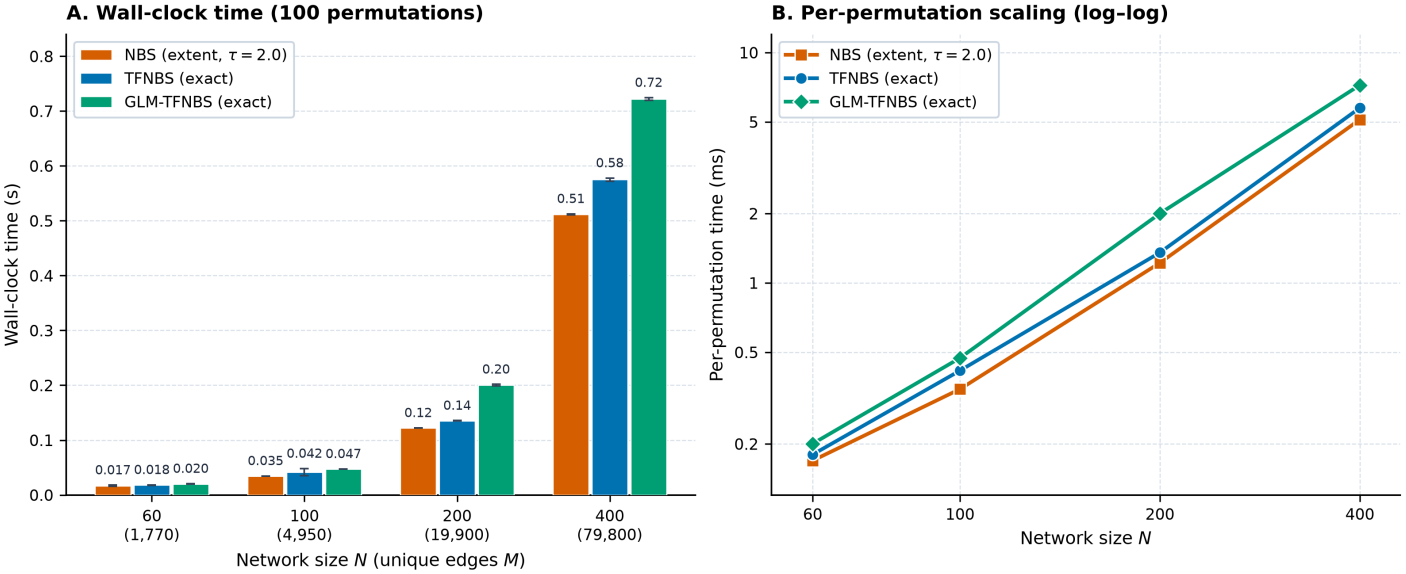
Mean execution time over three repeats across parcellation sizes (*N* ∈ {60, 100, 200, 400}) for nbs (extent, *τ* = 2.0, *n* = 30/group), exact two-sample tfnbs (*n* = 30/group), and single-predictor exact glm_tfnbs (*n* = 30 total, no nuisance covariates). (A) Mean elapsed time (± SD) for 100 joint two-tailed permutations (repeat SD ≤ 0.0065 s). (B) Mean milliseconds per permutation on logarithmic axes. Serial single-threaded execution on Apple M5 Pro, excluding 3 warm-up permutations.

We timed complete runs at 1,000 and 5,000 permutations for three study scales on the same Apple M5 Pro (three repeats after 3 warm-up permutations, joint two-tailed calibration, exact TFNBS defaults; Table 6). The scenarios covered a typical study (*N* = 200, 19,900 edges, *n* = 60 total), a high-resolution parcellation (*N* = 400, 79,800 edges, *n* = 60 total), and a large ABIDE-scale cohort (*N* = 200, *n* = 764 total). In the covariate glm_tfnbs runs, each model included one predictor of interest and two nuisance covariates. At *N* = 200 and *n* = 60, single-threaded two-sample nbs took 0.72 s (1,000 permutations) and 3.51 s (5,000) at *τ* = 2.0, nearly identical to the default *τ* = 3.0 (0.69 s and 3.58 s). Exact two-sample tfnbs took 0.95 s and 4.51 s (1.26–1.28× nbs). Adding two nuisance covariates at *n* = 60 increased single-threaded exact glm_tfnbs wall time to 4.78 s (1,000) and 26.49 s (5,000). Four parallel workers (use_mp=True, n_processes=4) reduced 5,000 permutations to 7.37 s (3.6× speedup; worker-spawn overhead limited the 1,000-permutation speedup to 1.5×, 3.11 s). At *N* = 400 and *n* = 60 (5,000 permutations), single-threaded exact two-sample tfnbs finished in 20.05 s, and covariate glm_tfnbs finished in 108.49 s (1.8 min) single-threaded and 36.99 s with four workers (2.9× speedup). At ABIDE I scale (*N* = 200, *n* = 764, 5,000 permutations), covariate glm_tfnbs completed in 289.49 s (4.8 min) single-threaded and 110.14 s (1.8 min) with four workers (2.6× speedup). Per-permutation glm_tfnbs cost is higher than in Table 5 because doubling *n* (60 versus 30) and adding two nuisance covariates increases Freedman–Lane residualization and refitting work. Conversely, amortizing fixed setup across 5,000 permutations lowered two-sample tfnbs cost (0.90 versus 1.35 ms/perm at *N* = 200; 4.01 versus 5.75 ms/perm at *N* = 400).

**Table 6.** Directly measured full-permutation wall-clock runtimes (mean ± SD across three repeats, excluding 3 warm-up permutations) for realistic study scales on Apple M5 Pro (18 cores, 24 GB RAM, two_tailed=True, within-module dense data, exact TFNBS defaults). Two-sample nbs (extent) and tfnbs use *n* = 30/group (*n* = 60 total); glm_tfnbs includes one tested predictor and two nuisance covariates. Repeat SDs below 0.005 s are reported as *<* 0.01.

| **Scenario (*N*, *n*)** | **Edges** | **Method** | **Perms** | **Workers** | **Wall time (s)** | **ms/perm** |
|---|---|---|---|---|---|---|
| Typical (200, 60) | 19,900 | nbs (*τ*=2.0) | 1,000 | 1 | 0.72± < 0.01 | 0.724 |
| Typical (200, 60) | 19,900 | nbs (*τ*=2.0) | 5,000 | 1 | 3.51 ± 0.10 | 0.702 |
| Typical (200, 60) | 19,900 | nbs (*τ*=3.0) | 1,000 | 1 | 0.69± < 0.01 | 0.694 |
| Typical (200, 60) | 19,900 | nbs (*τ*=3.0) | 5,000 | 1 | 3.58 ± 0.06 | 0.716 |
| Typical (200, 60) | 19,900 | tfnbs (exact) | 1,000 | 1 | 0.95± < 0.01 | 0.946 |
| Typical (200, 60) | 19,900 | tfnbs (exact) | 5,000 | 1 | 4.51 ± 0.03 | 0.901 |
| Typical (200, 60) | 19,900 | glm_tfnbs (+2 cov.) | 1,000 | 1 | 4.78 ± 0.03 | 4.781 |
| Typical (200, 60) | 19,900 | glm_tfnbs (+2 cov.) | 5,000 | 1 | 26.49 ± 0.25 | 5.297 |
| Typical (200, 60) | 19,900 | glm_tfnbs (+2 cov.) | 1,000 | 4 | 3.11 ± 0.01 | 3.110 |
| Typical (200, 60) | 19,900 | glm_tfnbs (+2 cov.) | 5,000 | 4 | 7.37 ± 0.07 | 1.474 |
| High-res (400, 60) | 79,800 | tfnbs (exact) | 5,000 | 1 | 20.05 ± 0.11 | 4.009 |
| High-res (400, 60) | 79,800 | glm_tfnbs (+2 cov.) | 5,000 | 1 | 108.49 ± 2.49 | 21.697 |
| High-res (400, 60) | 79,800 | glm_tfnbs (+2 cov.) | 5,000 | 4 | 36.99 ± 1.09 | 7.397 |
| ABIDE-scale (200, 764) | 19,900 | glm_tfnbs (+2 cov.) | 5,000 | 1 | 289.49 ± 10.07 | 57.899 |
| ABIDE-scale (200, 764) | 19,900 | glm_tfnbs (+2 cov.) | 5,000 | 4 | 110.14 ± 1.01 | 22.027 |

### 4.5 Empirical workflows

Primary empirical analyses used exact piecewise TFNBS, a joint two-tailed null (two_tailed=True), 5,000 permutations, seed=42, *α* = 0.05, and no tail acceleration.

#### Multi-site analysis of ABIDE I (n = 764, 15 sites)

We analyzed the Configurable Pipeline for the Analysis of Connectomes (CPAC) filt_global Craddock-200 (CC200) release of ABIDE I (Cameron et al., 2013; Craddock et al., 2012; Di Martino et al., 2014). From the 871 participants with CC200 time-series files in the CPAC filt_global release, quality filtering excluded 25 with fewer than 100 frames, 10 with mean framewise displacement (FD) above 0.5 mm, and 72 from five sites with fewer than 10 ASD or 10 HC participants. This left 764 participants (356 autism spectrum disorder [ASD], 408 healthy controls [HC]) across 15 sites. Six controls had constant-ROI dropout: four controls across NYU and TRINITY lost one parcel each, one PITT control lost two parcels, and one SBL control lost nine parcels. No ASD participant was incomplete (6*/*408 versus 0*/*356, two-sided Fisher *p* = 0.033), so missingness was not balanced across groups, and we repeated the analyses in the 758 complete cases (Table 8). Under missing=“available_case” (flagged as exploratory under heterogeneous observation masks; Section 5), these dropouts affected 1,755 edges across eight observation patterns (*n*_*e*_ = 759–764, residual df 740–745 for diagnosis and 741–746 for age). Upfront BNA-246 + SUIT annotation (cerebellum=“anatom”) partitioned the 200 parcels into 11 annotation categories (138 Yeo-7 cortical, 13 Cerebellum, 15 Subcortical, plus 27 Mixed and 7 Unassigned technical categories). These categories were used for all network-pair summaries and primary block-aware operators; sensitivity to excluding the 34 technical parcels is summarized in Table 8.

Pre-inference motion_qc confirmed higher mean FD in ASD than in HC (0.111 versus 0.089 mm, overall mean 0.100 mm, Welch *p* = 8.34 × 10^−5^). Motion correlated with connectivity across 41.01% of edges (BH *q <* 0.05, mean |*r*| = 0.0806) and across participants (mean FD versus mean functional connectivity [FC] *ρ* = +0.435, *p* = 1.21 × 10^−36^, Supplementary Figure S1). This motion association was distance-dependent for both signed QC–FC (Spearman(*r*, distance) = −0.436, as computed by motion_qc) and magnitude (Spearman(|*r*|, distance) = −0.152, first-quartile [Q1] mean |*r*| = 0.1004 versus fourth-quartile [Q4] 0.0720). These diagnostics motivated mean FD adjustment in all covariate GLMs.

Across four exact-TFNBS ASD–HC specifications (Figure 1B, Figure 5A), adding age, sex, mean FD, and site handling reduced detections by 19–22% relative to an unadjusted baseline model (diagnosis-only GLM, 1,416 edges: 806 positive, 610 negative). The three adjusted strategies gave closely aligned totals and network-pair profiles: nuisance-only ComBat without site terms (1,098 edges), site indicators with within-site permutations (1,119), and combined ComBat with site indicators and strata (1,144: 561 ASD > HC, 583 HC > ASD). The unadjusted and ComBat-only models used unrestricted permutations, whereas both models with site indicators permuted participants within sites. We used the combined ComBat and site-adjusted model for anatomical reporting and compared it with the other specifications to assess sensitivity to adjustment. Because age, sex, mean FD, and site were added together, this reduction reflects their combined adjustment rather than any single confound.

**Fig. 5.**
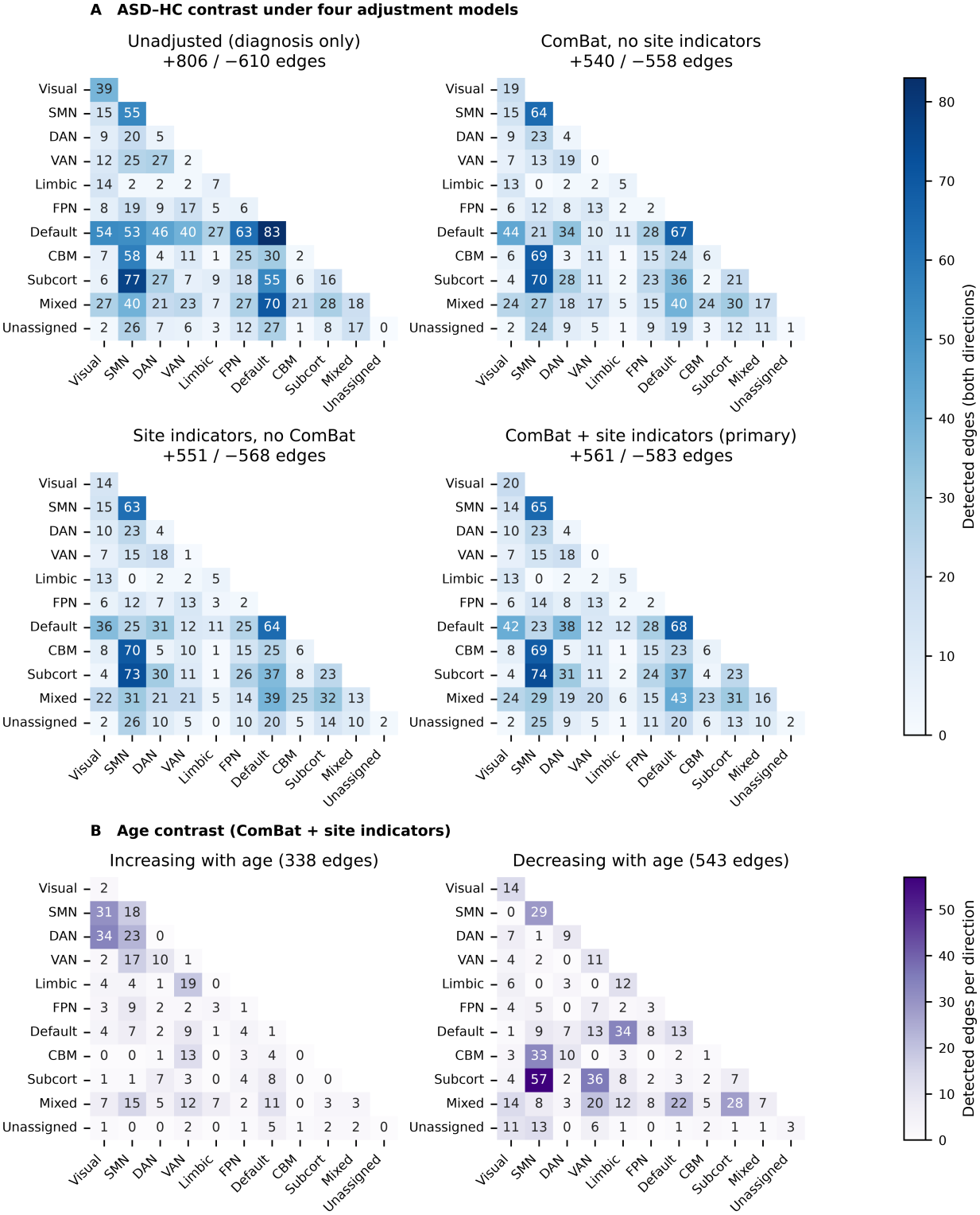
Multi-site ABIDE I CC200 workflow (764 participants, 15 sites, 5,000 permutations, exact TFNBS, two_tailed=True). Cells count detected edges within (diagonal) or between (off diagonal) the 11 BNA-246 + SUIT parcel categories. Each symmetric count matrix is shown as its lower triangle and diagonal. (A) ASD–HC counts, both directions combined, under four exact-TFNBS GLM specifications: unadjusted baseline (diagnosis only), nuisance-only ComBat without site indicators, site indicators with within-site permutations, and ComBat combined with site indicators and within-site permutations (primary specification). Panel titles give ASD > HC (+) and HC > ASD (−) totals, and the four matrices share one color scale. (B) Exact-TFNBS age detections under the primary specification, for connectivity increasing (338 edges) and decreasing (543 edges) with age, on a second shared color scale. Mixed and Unassigned are technical labels.

**Fig. 6.**
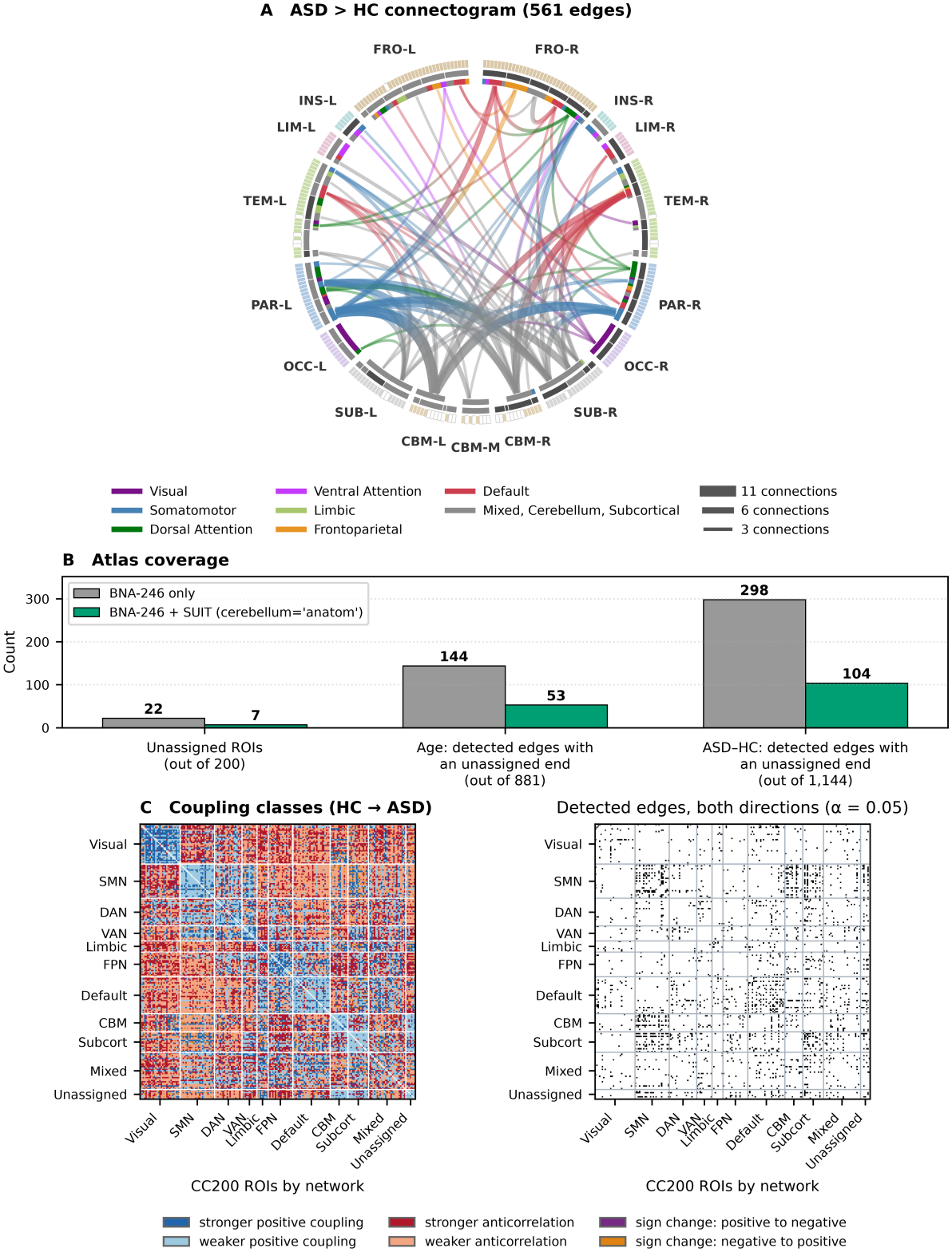
ABIDE I CC200 post-inference anatomical reporting after combined ComBat and site adjustment. (A) BNA-246 + SUIT lobe-ordered connectogram for ASD > HC (561 detected edges, 193 of 200 ROIs placed, 58 edges touching an unplaced ROI), showing the top 80 gyrus-pair chords by count (249 edges, 44%). (B) Descriptive coverage before and after enabling cerebellum=“anatom” for unassigned parcels (22 to 7) and detected edges with an unassigned endpoint (Age 144 to 53, ASD–HC 298 to 104). (C) Descriptive ASD–HC coupling-class matrix (left; homology is unknown for projected CC200 ROIs) beside the edges detected at joint *α* = 0.05 in either direction (right). Coupling classes are shown for all edges and do not indicate significance.

On this primary ASD–HC fit, coupling-class decomposition showed that most ASD > HC detections reflected weaker anticorrelation (365*/*561, 65.1%) rather than stronger positive coupling (98, 17.5%) or sign changes (98, 17.5%). In contrast, most HC > ASD detections reflected weaker positive coupling (400*/*583, 68.6%, Figure 6C). Anatomically, HC > ASD concentrated within Default Mode (67) and Somatomotor (63) systems, while ASD > HC concentrated in Somatomotor–Subcortical (74) and Cerebellum–Somatomotor (68) pairs, matching the cortical underconnectivity and subcortico-cortical overconnectivity reported on an overlapping ABIDE I sample (Di Martino et al., 2014). In Cerebellum–Somatomotor, 62*/*68 (91.2%) ASD > HC edges were attenuated anticorrelations, whereas Somatomotor–Subcortical split across stronger positive coupling (28), weaker anticorrelation (24), and sign changes (22). Reading ASD > HC as uniformly increased positive coupling would therefore misdescribe most detected edges on these global-signal-regressed data.

For cross-sectional age, the combined ComBat and site-adjusted GLM preserved sex and mean FD while pooling groups without a diagnosis term (Figure 5B). Exact TFNBS detected 338 positive edges (led by Visual–Dorsal Attention, 34, and Visual– Somatomotor, 31) and 543 negative edges (led by Somatomotor–Subcortical, 57, and Ventral Attention–Subcortical, 36). Mean age was similar across groups (ASD 17.2 ± 8.1 versus HC 16.9 ± 7.0 yr, Welch *p* = 0.548), though omitting diagnosis makes these coefficients cross-sectional trends averaged over diagnostic groups rather than diagnosis-adjusted or longitudinal effects.

Choice of inferential unit and operator yielded 54 individually supported edges under edge-wise max-statistic correction (tstat) versus two supported components comprising 3,353 edges under fixed-threshold NBS (nbs, *τ* = 2.0; Table 7). Block-level cnbs supported three of 66 tested network blocks under Bonferroni correction: positive Ventral Attention–Limbic (*p* = 0.013), negative within-Limbic (*p* = 0.013), and negative Default Mode–Limbic (*p* = 0.026). In contrast, tfnbs identified enhanced edge scores in visual–attention and subcortico-cortical blocks without supported block means. Across 36 (*E, H*) settings (Supplementary Figure S2), all three TFNBS-family operators produced detections in every cell, with narrower count spans for ni_tfnbs (12–177 pos, 56–329 neg) and fbc_tfnbs (53–149, 146–264) than graph tfnbs (23– 1,837, 67–2,189). Restricting to complete cases (758 × 200) or assigned parcels (764 × 166) preserved effect estimates closely 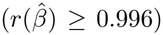, with higher edge-set Jaccard overlap for parcel restriction (0.969–1.000) than for complete-case restriction (0.860– 0.899, Table 8).

**Table 7.** ABIDE I CC200 Age contrast across seven operator settings (764 participants, combined ComBat and site-adjusted GLM, 5,000 permutations, *α* = 0.05). Counts report upper-triangular edges, with cnbs and nbs projecting supported blocks and components onto constituent edges.

| **Method** | **Positive** | **Negative** | **Total shown** | **Inferential unit & characteristic** |
|---|---|---|---|---|
| tstat | 10 | 44 | 54 | Raw edge, permutation maximum |
| ni_tfnbs | 35 | 133 | 168 | Enhanced edge (density-weighted block prior) |
| fbc_tfnbs | 75 | 183 | 258 | Enhanced edge (*m*<sub>min</sub> = 3 block prior) |
| cnbs | 88 | 244 | 332 | 1 positive / 2 negative blocks (Bonfer-roni) |
| tfnbs | 338 | 543 | 881 | Enhanced edge (*E* = 0.4, *H* = 3.0, exact) |
| nbs (*τ* = 3.0) | 372 | 530 | 902 | 1 positive / 1 negative component (extent) |
| nbs (*τ* = 2.0) | 1,553 | 1,800 | 3,353 | 1 positive / 1 negative component (extent) |

**Table 8.** ABIDE I CC200 subset sensitivity checks comparing complete-case (758 × 200) and assigned-ROI (764 × 166) fits against the primary 764 × 200 available_case analysis. Jaccard compares detected edge sets on common parcels, and 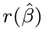 correlates contrast estimates. The final row summarizes nbs (*τ* = 2.0, 3.0) and cnbs.

| **Comparison** | **Contrast / method** | **Jaccard** | $r(\hat{\beta})$ |
|---|---|---|---|
| 758 × 200 vs 764 × 200 | ASD–HC (tfnbs) | 0.899 | 0.999 |
| 758 × 200 vs 764 × 200 | Age (tfnbs) | 0.860 | 0.996 |
| 764 × 166 vs 764 × 200 | ASD–HC (tfnbs) | 0.969 | 1.000 |
| 764 × 166 vs 764 × 200 | Age (tfnbs) | 0.984 | 1.000 |
| 764 × 166 vs 764 × 200 | Age (nbs / cnbs) | 0.994–1.000 | 1.000 |

Comparing the BNA-246 + SUIT annotation (cerebellum=“anatom”) against BNA-246 alone quantified the descriptive gain in cerebellar coverage (Figure 1D, Figure 6B). Enabling SUIT labeled 15 of 22 previously unassigned CC200 parcels (13 Cerebellum, median cerebellar share 0.858, and 2 mixed). It reduced detected edges with an unassigned endpoint from 144 to 53 for age and from 298 to 104 for ASD–HC.

In the annotated maps, 83*/*881 (9.4%) age detections and 171*/*1,144 (14.9%) ASD–HC detections touched a cerebellar parcel. Among those 171 ASD–HC edges, 131 (76.6%) lay in ASD > HC, linking cerebellum mainly with sensorimotor, parietal, and temporal cortex (Figure 6A). Crossed (59) and ipsilateral (57) counts were similar; whether this reflects coarse CC200 parcel resolution relative to contralateral cerebellar organization (Buckner et al., 2011) was not tested. These shares describe anatomical coverage rather than enrichment, and projected CC200 parcels leave interhemispheric homology unknown (Figure 6C).

#### Paired eyes-open and eyes-closed recordings (IHB n = 84, Beijing n = 48)

Paired sign-flipping tested eyes-closed (EC) minus eyes-open (EO) connectivity (EC - EO, group2 - group1) in two independent cohorts (Costumero et al., 2020; Han et al., 2023; Liu et al., 2013; Medvedeva et al., 2026; Patriat et al., 2013; Yan et al., 2009): Institute of the Human Brain (IHB, *n* = 84) and Beijing (*n* = 48, initial eyes-closed run run-0, denoted EC0). In Beijing, the primary contrast paired the initial eyes-closed scan (EC0, always acquired first) with the subsequent eyes-open scan (whose order relative to the second eyes-closed scan, EC1, was randomized), so eye state and acquisition order varied together (Liu et al., 2013). Dropping 18 Schaefer-200 parcels that fell below a 10% voxel-coverage mask in IHB left 182 aligned parcels (16,471 edges) in both cohorts. Under default joint two-tailed calibration, exact TFNBS detected 2,228 edges in IHB (1,188 EC > EO, 1,040 EO > EC), compared with 2,366 edges (1,275 and 1,091, Jaccard 0.942) under separate per-tail calibration.

In Beijing run-0 (*n* = 48), exact TFNBS detected 1,919 EC > EO and 1,344 EO > EC edges. Between IHB (*n* = 84) and Beijing run-0, individual-edge overlap at *p <* 0.05 was limited (Jaccard 0.171 for EC > EO and 0.183 for EO > EC; edge-wise −log_10_ *p* Spearman 0.255 and 0.253). Across the 27 Yeo-7 network pairs containing at least one edge (a single Limbic parcel leaves no within-Limbic edge), block sums (∑ − log_10_ *p* across all 16,471 tested edges) showed positive cross-cohort Pearson correlations of +0.783 (EC > EO) and +0.603 (EO > EC; Figure 7A). Visual–Somatomotor produced the largest EC > EO block sum in both cohorts. In terms of detected edge counts, eyes-closed recordings showed higher fitted connectivity between Visual and Somatomotor (331 edges in IHB, 535 in Beijing) and Default Mode systems (143 in IHB, 540 in Beijing, the largest Beijing EC > EO count). Conversely, eyes-open recordings showed higher fitted connectivity between Visual and both Dorsal Attention (242, 277) and Ventral Attention networks (250, 146). Other pairs disagreed. Within the Visual network, most detections were EC > EO in IHB (161 versus 15 EO > EC) but EO > EC in Beijing (213 versus 14), with mean contrasts of +0.072 and −0.123 on the Fisher-*z* scale. Visual–Frontoparietal detections were mainly EO > EC in IHB (205 versus 9) and mixed in Beijing (55 versus 90 EC > EO), and Default Mode–Somatomotor detections were frequent only in Beijing (258 EO > EC, versus 42 in IHB). Because eye state and scan order varied together in Beijing, these differences cannot be attributed to cohort alone. Because the network pairs vary in size and share parcels, these block-sum correlations summarize agreement descriptively rather than serving as a formal replication test.

**Fig. 7.**
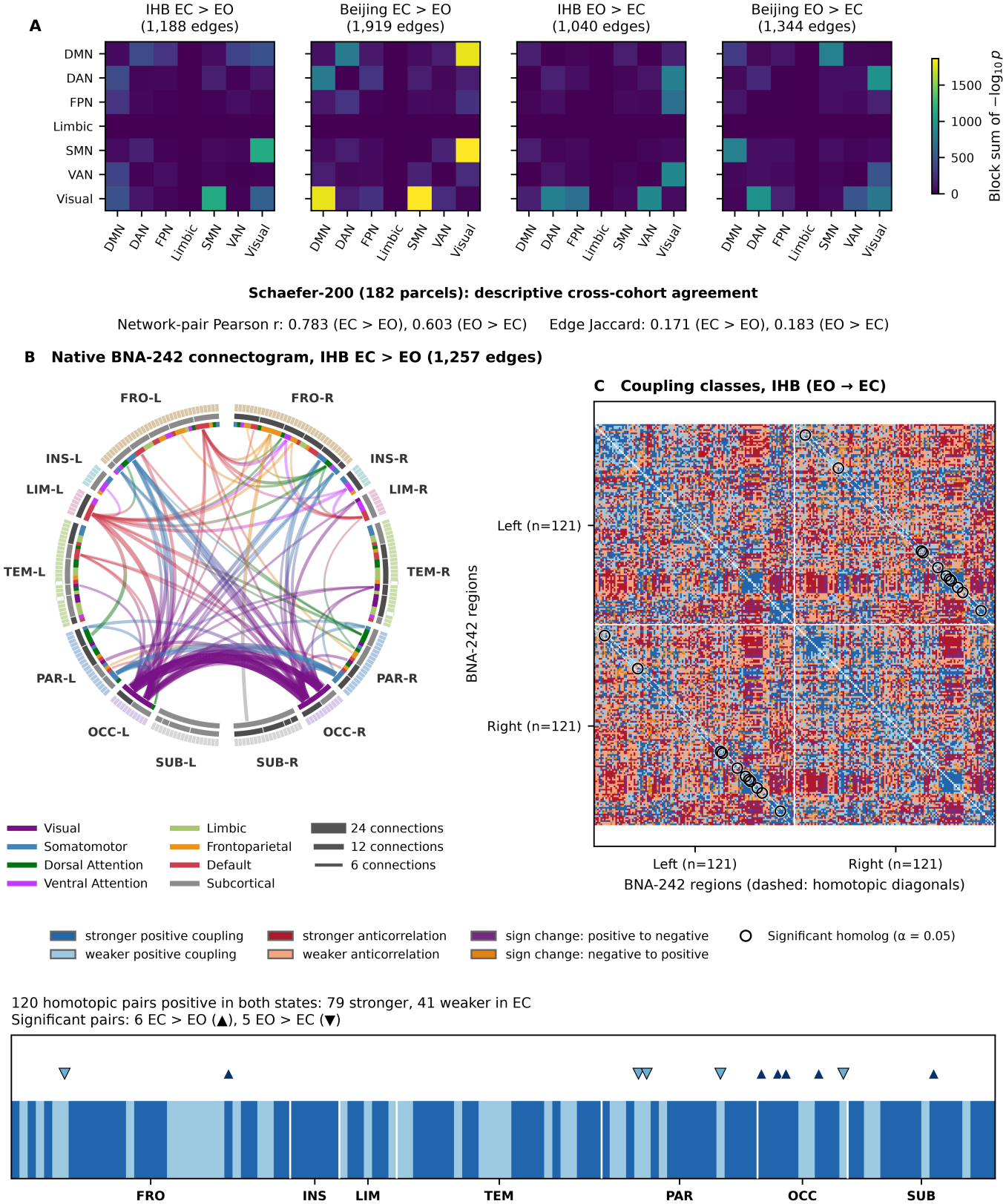
Open–Close paired EC - EO workflow (IHB *n* = 84, Beijing *n* = 48). (A) Yeo-7 block sums (∑ − log_10_ *p*) for EC > EO and EO > EC in IHB and Beijing on a shared color scale. Cross-cohort Pearson correlations over the 27 network pairs with at least one edge were +0.783 (EC > EO) and +0.603 (EO > EC). (B) Native BNA-242 lobe-ordered connectogram for IHB EC > EO (1,257 detected edges, all 242 ROIs placed), displaying the top 90 gyrus-pair chords by count (554 edges, 44%). (C) Native BNA-242 coupling-class matrix for IHB, with circles marking the 11 homolog_id homotopic pairs passing *α* = 0.05 and the bottom strip summarizing all 120 homotopic pairs (79 stronger and 41 weaker positive coupling under EC).

Connectivity also differed between the first and second eyes-closed scans in Beijing (EC1 - EC0, *n* = 47, excluding one participant with an incomplete second run of 53*/*240 volumes; Supplementary Figure S3). Exact TFNBS detected 972 edges (556 positive, 416 negative), indicating nonzero run-to-run variation in this cohort. This map was inversely related to the primary EC0 - EO map: contrast estimates correlated at *r* = −0.33 across the 16,471 edges. Detections in the same direction rarely coincided (9 and 1 shared edges, against 65 and 34 expected if edges were independent), whereas detections in opposite directions coincided more often than expected (124 and 139, against 48 and 45). An inverse relation is expected because EC0 enters the two contrasts with opposite signs. The comparison therefore cannot separate an effect of the first scan from noise shared through EC0, and we report it descriptively rather than as a test of specificity or replication.

Using native Brainnetome IDs (BNA-242) enabled direct interhemispheric matching without volumetric projection (Figure 7B–C). Four inferior-temporal and parahippocampal dropout regions (IDs 101, 102, 109, 118) were excluded, leaving 121 left and 121 right parcels with two unpaired regions (117 L and 110 R). Native BNA-242 TFNBS detected 1,257 EC > EO and 1,251 EO > EC edges in IHB (1,996 and 1,360 in Beijing). In IHB, plot_coupling_classes() resolved all 120 complete homotopic pairs (123 exist in full BNA-246), all positively coupled in both states (79 stronger and 41 weaker under EC). Eleven pairs passed *α* = 0.05 (6 EC > EO, including 4 occipital, and 5 EO > EC, including 3 parietal), showing shifts in positive homotopic coupling strength rather than sign reversals.

## 5 Discussion

ConnInfPy separates the model fitted at each edge from the rule used to combine evidence across the network. The same group contrast can therefore be tested at several scales while holding both the covariates and the resamples fixed. Reference comparisons confirmed agreement on shared calculations (Section 4.1), and Appendix B (Table 9) summarizes how these capabilities compare across five related toolboxes. In the ten simulated effect topologies, no scoring rule recovered the largest fraction of planted edges throughout, and the consequences for localization were clearest when effects occupied only part of a functional block.

**Table 9.**
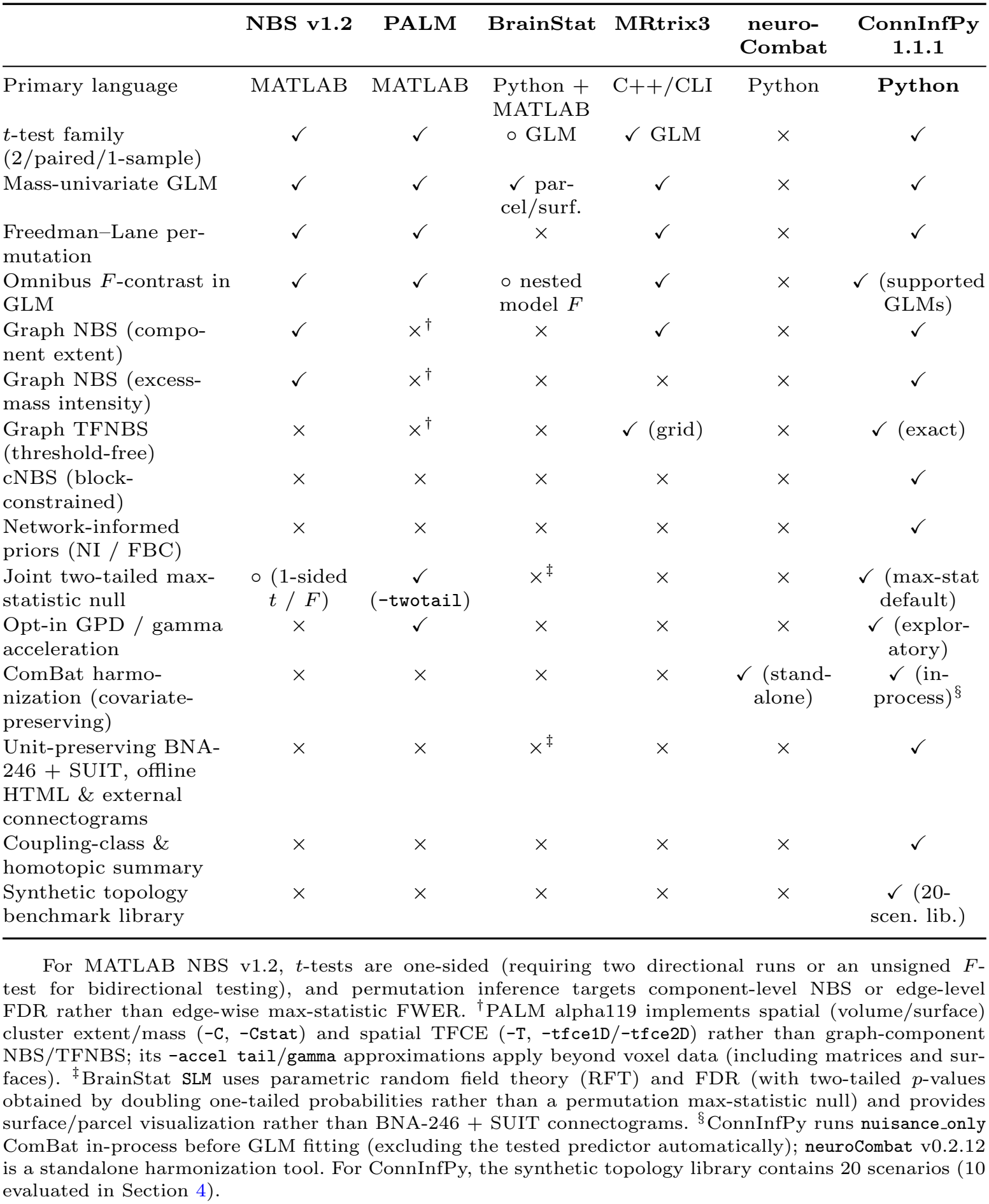
Documented feature coverage of ConnInfPy 1.1.1 against five selected public toolboxes: MATLAB NBS v1.2 (Zalesky et al., 2010), PALM alpha119 (Winkler et al., 2014), BrainStat (SLM workflow; Larivière et al., 2023), MRtrix3 v3.0.3 connectomestats (Tournier et al., 2019), and Python neuroCombat v0.2.12 (Fortin et al., 2018, 2017). ✓ supported; ◦ partial or restricted as noted; × not documented for this workflow in the cited version.

|  | **NBS v1.2** | **PALM** | **BrainStat** | **MRtrix3** | **neuro-Combat** | **ConnInfPy 1.1.1** |
|---|---|---|---|---|---|---|
| Primary language | MATLAB | MATLAB | Python + MATLAB | C++/CLI | Python | **Python** |
| *t*-test family (2/paired/1-sample) | ✓ | ✓ | ∘ GLM | ✓ GLM | × | ✓ |
| Mass-univariate GLM | ✓ | ✓ | ✓ par-cel/surf. | ✓ | × | ✓ |
| Freedman–Lane per-mutation | ✓ | ✓ | × | ✓ | × | ✓ |
| Omnibus *F*-contrast in GLM | ✓ | ✓ | ∘ nested model *F* | ✓ | × | ✓ (supported GLMs) |
| Graph NBS (compo-nent extent) | ✓ | ×<sup>†</sup> | × | ✓ | × | ✓ |
| Graph NBS (excess-mass intensity) | ✓ | ×<sup>†</sup> | × | × | × | ✓ |
| Graph TFNBS (threshold-free) | × | ×<sup>†</sup> | × | ✓ (grid) | × | ✓ (exact) |
| cNBS (block-constrained) | × | × | × | × | × | ✓ |
| Network-informed priors (NI / FBC) | × | × | × | × | × | ✓ |
| Joint two-tailed max-statistic null | ∘ (1-sided *t* / *F*) | ✓ (-twotail) | ×<sup>‡</sup> | × | × | ✓ (max-stat default) |
| Opt-in GPD / gamma acceleration | × | ✓ | × | × | × | ✓ (explor-atory) |
| ComBat harmo-nization (covariate-preserving) | × | × | × | × | ✓ (stand-alone) | ✓ (in-process)<sup>§</sup> |
| Unit-preserving BNA-246 + SUIT, offline HTML & external connectograms | × | × | ×<sup>‡</sup> | × | × | ✓ |
| Coupling-class & homotopic summary | × | × | × | × | × | ✓ |
| Synthetic topology benchmark library | × | × | × | × | × | ✓ (20-scen. lib.) |

For MATLAB NBS v1.2, *t*-tests are one-sided (requiring two directional runs or an unsigned *F*-test for bidirectional testing), and permutation inference targets component-level NBS or edge-level FDR rather than edge-wise max-statistic FWER. <sup>†</sup>PALM alpha119 implements spatial (volume/surface) cluster extent/mass (-C, -Cstat) and spatial TFCE (-T, -tfce1D/-tfce2D) rather than graph-component NBS/TFNBS; its -accel tail/gamma approximations apply beyond voxel data (including matrices and surfaces). <sup>‡</sup>BrainStat SLM uses parametric random field theory (RFT) and FDR (with two-tailed *p*-values obtained by doubling one-tailed probabilities rather than a permutation max-statistic null) and provides surface/parcel visualization rather than BNA-246 + SUIT connectograms. <sup>§</sup>ConnInfPy runs nuisance\_only ComBat in-process before GLM fitting (excluding the tested predictor automatically); neuroCombat v0.2.12 is a standalone harmonization tool. For ConnInfPy, the synthetic topology library contains 20 scenarios (10 evaluated in Section 4).

When same-sign effects filled a predefined block in our simulations, cNBS supported the block and its map included all planted edges. When the effect occupied only part of the block, drawing all its edges extended the map beyond the planted effect (Figure 3). In both cases the test concerns mean connectivity within or between functional systems. Locating the affected connections within those systems calls for a different use of the same partition (Dai et al., 2022; Noble & Scheinost, 2020).

The two block-prior methods use the partition to enhance individual edge scores. For fragmented within-module effects at Δ*r* = 0.125, FBC-TFNBS recovered 0.48 of planted edges, compared with 0.38 for NI-TFNBS and 0.33 for graph TFNBS. NBS extent at *τ* = 3.0 recovered a similar fraction (0.47), with a higher mean false-discovery proportion after projection onto edges (0.08 versus 0.02). Averaged over the ten topologies, NBS extent and FBC-TFNBS also recovered similar fractions (0.30 and 0.29). The advantage of FBC-TFNBS on fragmented effects was therefore more precise localization with edge-level inference rather than higher recovery. This precision did not extend to effects that cross the predefined blocks: on the two chain topologies its mean false-discovery proportion reached 0.10–0.11, whereas NI-TFNBS stayed at or below 0.030 on all ten. For hub and rich-club effects, NBS at *τ* = 3.0 recovered more planted edges than the two block-prior methods. At the more permissive threshold of *τ* = 2.0, components scored by excess mass could bridge modules and include unaffected edges (Table 4).

Exact integration removes the choice of threshold-grid spacing for TFNBS. In the 100-permutation two-sample benchmark, evaluating the integral took 7–20% longer per permutation than testing NBS component extent at *τ* = 2.0 across parcellations of 60–400 regions (Table 5). The enhancement exponents still determine how much weight an edge receives from component extent and threshold height. When there is little prior information about topology, (*E, H*) = (0.4, 3.0) (Hao et al., 2024) offers a starting point alongside edge-wise max-statistic correction. Our parameter sweep used a 10-point grid, so the choice of exponents for exact integration remains open.

The empirical examples illustrate how resampling follows the study design. In multi-site ABIDE I, we used motion diagnostics to characterize the association of motion with connectivity (Power et al., 2014; Satterthwaite et al., 2013) and compared models with different forms of site adjustment for the same group contrast (Figure 5). Paired eyes-open and eyes-closed recordings illustrate within-participant sign flipping and descriptive comparison of functional-system summaries across cohorts without serving as formal replication tests (Figure 7). The cohorts agreed on several visual network pairs but showed opposite directions within the Visual network, so a positive correlation between network summaries does not imply agreement for each network pair. Interpretation in Beijing is limited by scan order, and the inverse relation between the primary and repeat-run contrasts is expected from the initial eyes-closed scan they share.

One benefit of saving the fitted result is that researchers can examine a supported subnetwork at several anatomical scales. For example, a table can list the regions joined by an NBS component and a connectogram can draw those connections, with both reports retaining the component-level corrected *p*-value. For completed edge-level runs and externally computed matrices, the interactive *Visualize* workspace enforces this unit-preserving boundary by blocking direct edge-level handoff for component-, block-, parameter-grid, and omnibus *F* outputs, and by keeping statistical detection (*p* ≤ *α*) separate from interactive display filtering (*p <* display threshold). Atlas coverage and display limits determine which regions and connections appear, so unplaced regions or absent chords do not indicate absence of an effect. Native Brainnetome identifiers allow homologous regions to be paired across hemispheres, whereas homology remains unknown for parcels projected from another atlas. Regional edge shares and BrainMap task profiles (Laird et al., 2011, 2005) provide descriptive anatomical and functional context rather than statistical enrichment tests. Brainnetome with optional SUIT coverage treats the BNA-246 volume as aligned to the FSL MNI152 grid (an assumption not encoded explicitly in the NIfTI header) without automatic nonlinear warping, leaves brainstem parcels unassigned, and lacks cerebellar tractography and BrainMap metadata (Diedrichsen et al., 2009; Fan et al., 2016). Its population tractography estimates also underrepresent long association and lateral callosal pathways (Fan et al., 2016).

The calibration results apply to the complete null under valid resampling. Strong edge-level family-wise error control under partial nulls would require additional assumptions for the TFNBS methods. The planted-effect comparisons likewise provide no formal guarantee of false discovery rate control for the block-prior methods. Strong heteroscedasticity can compromise exchangeability even with Welch’s *t* (Helwig, 2019), and ComBat adjustment cannot ensure exchangeability when site and the predictor of interest are strongly confounded. The main workflow supports single-level permutation strata (Winkler et al., 2015) and at most two repeated measurements per participant. When the set of observed participants varies across edges, joint calibration of the available-case maximum remains uncertain; the complete-case analysis provides a sensitivity check on the exploratory ABIDE I findings (Table 8). Empirical permutation probabilities are the basis for confirmatory inference, whereas the optional tail approximations remain exploratory.

Finally, the recovery comparisons concern stationary Gaussian networks with 60 nodes and 30 time points. Temporal autocorrelation, larger parcellations, and run-to-run changes in empirical fMRI limit extrapolation from these simulations. The block-prior results also depend on the partition and enhancement exponents, and the square-root scaling in NI-TFNBS is heuristic. Changing the partition changes which edges can support one another; for these methods, the choice of functional systems therefore belongs in the statistical design.

## 6 Conclusion

ConnInfPy combines edge-wise, component-level, threshold-free, and functional-block permutation tests with unit-preserving anatomical visualization in one Python framework. Reference comparisons confirmed numerical and Monte Carlo agreement with MATLAB NBS, PALM, and neuroCombat, and no rejection rate in the complete-null simulations significantly exceeded 0.05 after multiplicity adjustment. Across simulated effect topologies, recovery and projected-edge localization depended on the structure of the effect: at Δ*r* = 0.125 on fragmented within-module effects, fbc_tfnbs and fixed-threshold nbs (extent, *τ* = 3.0) recovered similar fractions of planted edges (48% and 47%) and graph tfnbs recovered 33%. Mean false-discovery proportion was lower for fbc_tfnbs than for projected nbs components (0.02 versus 0.08). On hub and rich-club effects, nbs recovered more edges than the TFNBS variants. Researchers can therefore select a primary operator aligned with the expected topology and inferential unit, and report alternative operators as reproducible sensitivity analyses under identical covariates and resamples.

Pairing anatomical connectograms with coupling-class maps adds the direction of coupling to a supported contrast without altering statistical support. In the ABIDE I analysis, 365 of the 561 edges with higher fitted connectivity in ASD reflected weaker anticorrelation, 98 stronger positive coupling, and 98 a change of sign (Figure 6C). In the paired IHB analysis, all 11 homotopic pairs passing *α* = 0.05 (out of 120) were positively coupled in both states, so those differences were changes in the strength of positive coupling (Figure 7C). The sign of a contrast alone does not separate these cases. Through interactive offline HTML connectograms, the standalone *Visualize* workspace, conninfpy plot connectogram, and BrainNet Viewer exports, ConnInfPy brings the same unit-preserving discipline to both completed edge-level runs and externally computed connectivity matrices, while pickle-free result archives allow tables and figures to be regenerated without repeating permutations.

Distributed via PyPI (v1.1.1) alongside open source code and a checksum-verified demonstration bundle, ConnInfPy supports reporting the tested contrast, inferential unit, and visual selection rules together. The high-level workflow currently covers at most two repeated measurements and single-level permutation strata. Future development can extend to multi-wave longitudinal resampling, (*E, H*) calibration under exact threshold integration, and optional template-warped atlas annotation.

## Supplementary information

Additional methodological details, a toolbox feature comparison, and supplementary figures are provided in Appendices A–C.

## Information sharing statement

The ConnInfPy 1.1.1 package is distributed via the Python Package Index at https://pypi.org/project/conninfpy/1.1.1/. Source code, validation benchmarks, and example workflow scripts are available at https://github.com/IHB-IBR-department/ConnInfPy, documentation and API references are hosted at https://ihb-ibr-department.github.io/ConnInfPy/, and a public interactive demonstration is available at https://conninfpy.streamlit.app/. The companion demonstration archive is archived on Zenodo at https://doi.org/10.5281/zenodo.25562707 and is verified and installed locally via conninfpy download-examples. It contains ABIDE I CC200 time series with a connectivity reconstruction script, paired IHB and Beijing eyes-open/eyes-closed time series in the Brainnetome and Schaefer-200 parcellations, reference *p*-value maps from the 5,000-permutation empirical analyses in Section 4.5 (computed with release 1.1.0; release 1.1.1 leaves the statistical procedures unchanged), and a standalone connectogram example with 57 synthetic spherical regions. The demonstration configurations in the archive use smaller permutation budgets or complete-case subsets and do not reproduce the manuscript analyses; separate instructions describe the comparison with the reference maps.

ABIDE I Craddock-200 (cpac/filt_global) derivatives and phenotypic tables are publicly available through the Preprocessed Connectomes Project (Cameron et al., 2013; Di Martino et al., 2014) (retrieved via nilearn.datasets.fetch_abide_pcp). Preprocessed resting-state time series (including the Schaefer-200 series used for the 182-ROI cross-cohort comparisons in Figures 7A and S3) and coverage masks for the IHB and Beijing eyes-open/eyes-closed cohorts are publicly available at https://disk.yandex.ru/d/fNz33QPwJQj7HQ, with preprocessing scripts at https://github.com/IHB-IBR-department/BenchmarkingEOEC (Medvedeva et al., 2026). Original raw data for the Beijing cohort (Liu et al., 2013) are available at https://fcon_1000.projects.nitrc.org/indi/retro/BeijingEOEC.html (supported by the National Natural Science Foundation of China, grant 30770594, and the National High Technology Program of China 863, grant 2008AA02Z405).

## Acknowledgements and funding

This study was carried out within the state assignment of the Ministry of Education and Science of the Russian Federation (IHB RAS budget project no. 125030703331-8).

## Author contributions

Irina Knyazeva led the conception and design of the study, the software architecture, and the manuscript writing. Tatiana Medvedeva and Maxim Korelov contributed to software development, data processing, validation analyzes, and manuscript writing. Maxim Kireev and Alexander Korotkov contributed to the interpretation of the results and manuscript revision. Denis Cherednichenko contributed resources and project administration. All authors read and approved the final manuscript.

## Declarations. Ethics approval

Data collection for the IHB cohort (Medvedeva et al., 2026) (“fMRI study of the brain supply of action performance”) was reviewed and approved by the Ethics Committee of the N.P. Bechtereva Institute of the Human Brain on 18 April 2013. The ABIDE I (Di Martino et al., 2014) and Beijing Eyes-Open/Eyes-Closed (Liu et al., 2013) analyses reused publicly available de-identified source datasets (links provided in the Information sharing statement).

## Competing interests

The authors declare no competing interests.

## A Methodological details

This appendix summarizes the mathematical definitions and resampling rules supporting Sections 2 and 3.

### Edge-wise modeling, harmonization, and permutation

For each participant *i* ∈ {1, …, *n*}, the Fisher-*z*-transformed connectivity matrix is *Y*_*i*_ ∈ ℝ^*N* ×*N*^, symmetric with zero diagonal and *M* = *N* (*N* − 1)*/*2 unique upper-triangular edges. When multi-site harmonization is enabled prior to inference, ComBat models each edge *j* for participant *i* at site *s* as

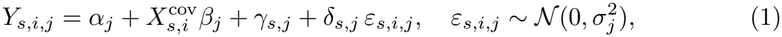

where 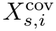 contains only the preserved nuisance covariates and excludes the tested predictor (Fortin et al., 2018, 2017; Johnson et al., 2007). Parametric empirical-Bayes site location (*γ*_*s,j*_) and scale (*δ*_*s,j*_) parameters are estimated by fixed-point iteration (tolerance 10^−4^, maximum 500 iterations) before site indicators and within-site permutation strata enter the GLM.

At the GLM stage, let *X* ∈ ℝ^*n*×*p*^ be the full design matrix with contrast vector *c* ∈ ℝ^*p*^ (or full-row-rank matrix *C* ∈ ℝ^*r*×*p*^ for omnibus *F*-tests). For edge *e*, let *I*_*e*_ index finite observations with vector *y*_*e*_, submatrix *X*_*e*_ = *X*[*I*_*e*_, :], sample size *n*_*e*_ = |*I*_*e*_|, and residual degrees of freedom df_*e*_ = *n*_*e*_ − rank(*X*_*e*_) (*X*_*e*_ = *X* on complete data). Using the Moore–Penrose pseudoinverse 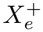, ordinary least squares gives 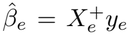 and 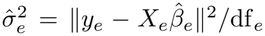, with contrast estimability verified as 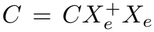 within numerical tolerance. Complete-data GLMs require df_*e*_ *>* 0 and raise an error on degenerate residual variance for nonzero contrasts. Available-case GLMs require finite observations from at least 80% of participants per edge, df_*e*_ ≥ 2, and per-pattern estimability. Non-qualifying edges are excluded from the tested family, and degenerate edge statistics are set to zero in exported effect and statistic maps. The edge-wise *t*- and *F*-statistics are

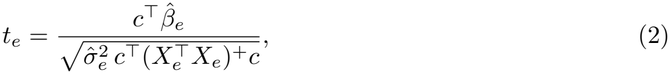

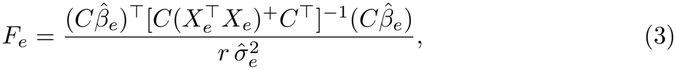

where signed statistics *T*_*e*_ split into nonnegative directional maps 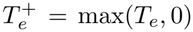 and 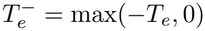, and omnibus *F*-tests produce a single unsigned map.

Under the null *Cβ*_*e*_ = 0, Freedman–Lane permutation constructs the reduced design *X*_0_ = *XQ*_0_ with columns of *Q*_0_ spanning ker *C* (retaining the common effect for equality contrasts such as *β*_1_ = *β*_2_). It fits *X*_0_[*I*_*e*_, :] to obtain 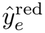 and 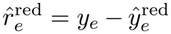 (Anderson & Legendre, 1999; Freedman & Lane, 1983; Winkler et al., 2014), and generates resampled responses

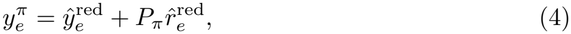

holding *X*_*e*_ fixed. ConnInfPy defaults to sign flipping when the constant vector lies in the column space of *X* and outside that of *X*_0_, and shuffles rows otherwise (within strata when supplied). On complete data, each draw acts identically across all edges per participant (sharing draw seeds across multi-contrast passes, with per-contrast multiplicity correction), and remains generally approximate in finite samples because reduced residuals are estimated. On available-case data, one global row ordering is shuffled within each stratum per draw. Each observation pattern drops absent source participants and assigns the remaining rows sequentially to its present destinations (while sign flipping applies one sign per participant everywhere observed). Because a participant’s residuals can map to different destinations across distinct observation patterns, valid pattern-wise shuffles do not establish joint invariance or max-statistic FWER control across heterogeneous masks.

### Network- and block-aware enhancement operators

*NBS (Zalesky et al*., *2010)*. At threshold *τ*, the suprathreshold graph is *G*_*τ*_ = {*e* : *T*_*e*_ *> τ*} under strict inequality, matching MATLAB NBS v1.2. Each connected component *C*_*k*_ is scored by extent *S*^NBS-ext^(*C*_*k*_) = |*C*_*k*_| or excess-mass intensity 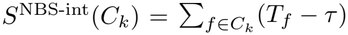.

*TFNBS* (*Baggio et al*., *2018*; *Hao et al*., *2024*; *Smith & Nichols, 2009)*. Let *w*_*e*_ be the nonnegative edge weight (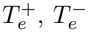, or 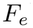) and *η*_*e*_(*h*) be the edge count of the connected component containing *e* at threshold *h*. Edges with *w*_*e*_ ≤ *h*_0_ score zero (default *h*_0_ = 1.65 for *t/β*, or *F*_0.90_(df_1_, df_2_) for omnibus *F* with common df_2_). For *w*_*e*_ *> h*_0_ and finite *E, H* ≥ 0,

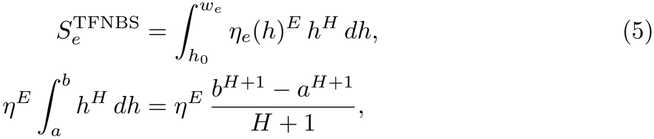

with defaults (*E, H*) = (0.4, 3.0). Edge weights are rounded to ten decimal places so tied values share threshold events, and constant-support intervals [*a, b*] are integrated analytically via a single descending union–find sweep (or per-block sweeps for block-prior variants), avoiding fixed-grid threshold discretization. An optional integer parameter n is retained only for backward compatibility with fixed-grid evaluation.

*cNBS (Noble & Scheinost, 2020), NI-TFNBS, and FBC-TFNBS*. Given a partition of *N* regions into *K* networks, each predefined block *B* (a within- or between-network pair) has signed cNBS mean over its estimable edges *B*_est_:

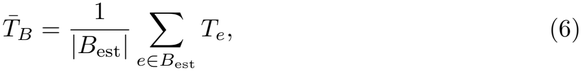

tested against its own permutation null (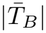 when two_tailed=True) and corrected across blocks via Bonferroni (default) or Benjamini–Hochberg. Replacing graph connectivity with suprathreshold block counts *k*_*B*_(*h*) = #{*f* ∈ *B* : *w*_*f*_ *> h*} and fixed eligible block capacity *M*_*B*_ (over the tested edge mask) yields the two edge-indexed block-prior operators:

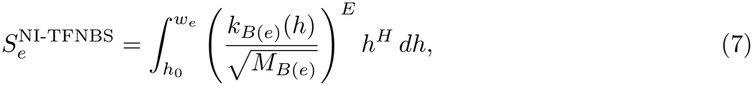

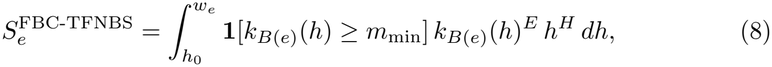

both integrated analytically across all edge weights with (*E, H*) = (0.4, 3.0). NI-TFNBS supports normalization=“sqrt” (shown), “linear” (*k*_*B*_*/M*_*B*_), and “none” (*k*_*B*_), whereas FBC-TFNBS enforces *m*_min_ = 3 with sub-threshold intervals contributing zero even when *E* = 0.

### Family-wise calibration, tail approximations, and atlas overlap

For signed max-statistic tests, ConnInfPy defaults to joint two-tailed calibration (two_tailed=True), forming 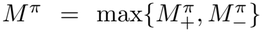 across *B* permutations (setting two_tailed=False calibrates directions separately and requires *α/*2 per tail if both are interpreted together). Empirical Monte Carlo *p*-values use the tie-inclusive Phipson–Smyth +1 estimator (Phipson & Smyth, 2010):

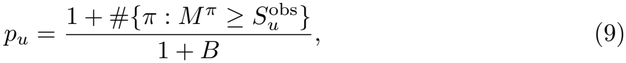

whereas cnbs and bh_fdr_perm compare each unit against its own permutation null before multiplicity adjustment (using |*T*_*e*_| in the two-tailed bh_fdr_perm path). Monte Carlo *p*-value estimation over *B* resamples is distinct from exact analytic TFNBS threshold integration.

Confirmatory analyses use empirical permutation *p*-values (acceleration=None). Opt-in GPD and gamma tail fits provide exploratory approximations when a unit has fewer than 10 empirical exceedances. The GPD branch tests candidate quantiles (0.75, 0.80, 0.85, 0.90, 0.95) with at least 10 strict exceedances. It fits parameters by method of moments without enforcing the fourth-moment bound (*ξ <* 1*/*4, versus *ξ <* 1*/*2 for finite variance), and rejects fits with an Anderson–Darling statistic above 2.5 (uncalibrated for this selection rule). The gamma branch fits null maxima with estimated location and no goodness-of-fit check. Failed fits revert to empirical values, continuous fits may be unsuitable for discrete NBS-extent maxima, and neither approximation has established FWER or power calibration.

For anatomical annotation at the tentorium cerebelli, Brainnetome BNA-246 labels take priority over the optional 1 mm SUIT cerebellar atlas. This clips 1,033 overlapping voxels (0.63% of cerebellar volume across 12 Brainnetome regions, with zero overlap in deep cerebellar nuclei) from the cerebellar mask.

### B Toolbox feature comparison

Table 9 compares documented feature coverage of ConnInfPy (release 1.1.1) against five selected public neuroimaging toolboxes covering component-level connectome testing, permutation GLMs, parcel/surface modeling, connectome threshold-free enhancement, and multi-site ComBat harmonization. It is a descriptive inventory of documented software capabilities, not evidence of numerical equivalence, statistical superiority, or identical inferential units.

BrainStat (Larivière et al., 2023) targets parcel-, vertex-, and voxel-wise linear modeling with parametric RFT/FDR inference and multimodal contextualization rather than connectome-specific NBS/TFNBS/cNBS enhancement or multi-site ComBat for edge matrices. MRtrix3 v3.0.3 (Tournier et al., 2019) provides connectomestats with graph NBS extent and fixed-grid TFNBS in C++. In contrast, ConnInfPy unifies NBS extent and intensity, exact TFNBS, cNBS, NI-TFNBS, FBC-TFNBS, in-process ComBat harmonization, and BNA-246 anatomical reporting in a single Python workflow. The main ConnInfPy workflow covers at most two repeated measurements per participant; a balanced within-participant factor with more levels has to be specified through the lower-level GLM functions.

## C Supplementary Figures

This appendix provides the five supplementary figures (Figures S1–S5) supporting the ABIDE I Craddock-200, Open–Close EO/EC, and synthetic benchmark analyses in Section 4.

**Fig. S1.**
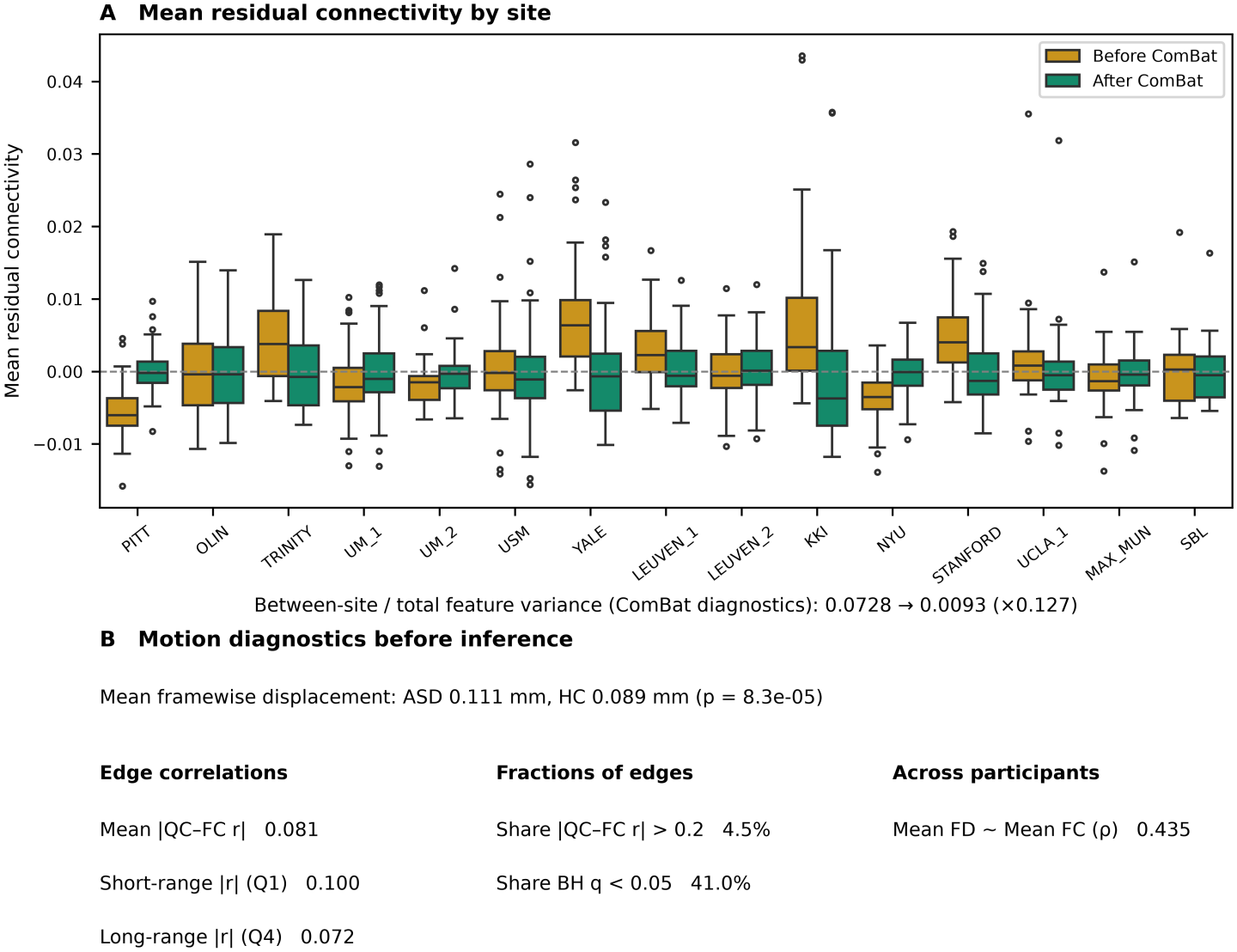
(A) ABIDE I Craddock-200 (*n* = 764, 15 sites, 19,900 edges) site-level mean residual functional connectivity before and after nuisance-only ComBat harmonization (missing=‘available_case’, identical valid-edge mask for pre/post residuals; between-site to total feature variance ratio reduced from 0.0728 to 0.0093, factor 0.127). Site sample sizes span *n* = 25– 172 (PITT 49, OLIN 27, TRINITY 44, UM_1 85, UM_2 33, USM 66, YALE 41, LEUVEN_1 28, LEUVEN_2 28, KKI 33, NYU 172, STANFORD 25, UCLA_1 62, MAX_MUN 45, SBL 26, ordered as plotted). Boxplots show site medians (center lines), interquartile ranges (IQR; boxes), whiskers extending to 1.5 × IQR, and individual outliers beyond the whiskers. (B) Pre-inference motion_qc QC–FC diagnostics across *n* = 764 participants: across edges, mean | *r*| = 0.081, 4.5% exceeded | *r*| *>* 0.2, 41.0% passed BH *q <* 0.05, and distance-quartile means dropped from 0.100 (Q1) to 0.072 (Q4; signed Spearman(*r*, distance) = −0.436, magnitude Spearman(| *r*|, distance) = −0.152). Across participants, mean FD correlated positively with mean FC (*ρ* = 0.435).

**Fig. S2.**
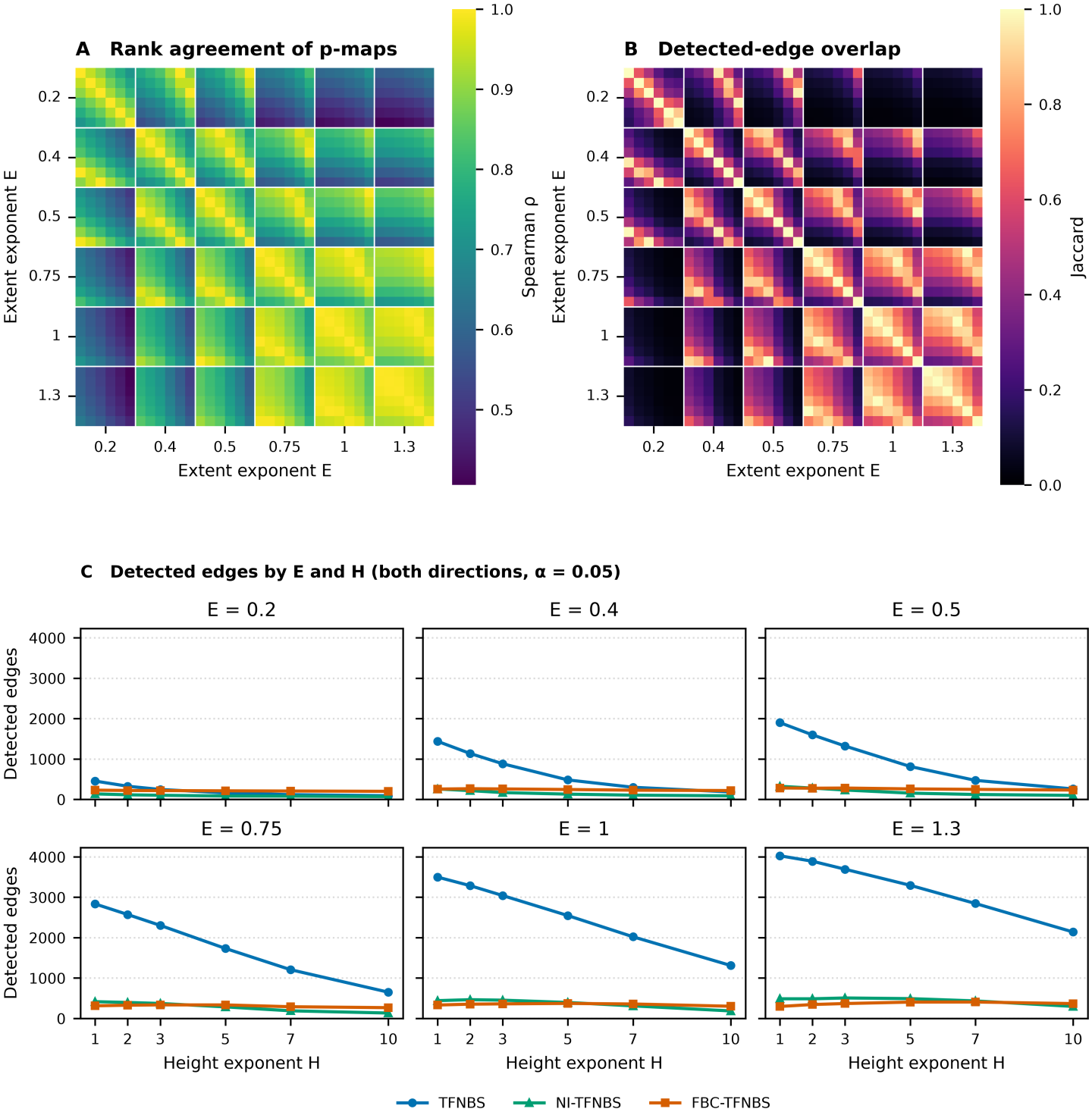
Sensitivity of the ABIDE I Craddock-200 age contrast to 36 combinations of the extent (*E*) and height (*H*) exponents (5,000 permutations, exact integration, two_tailed=True). (A) Rank correlation of −log_10_ *p* (Spearman *ρ*) and (B) detected-edge overlap (Jaccard) between settings for graph tfnbs, both for connectivity increasing with age. Settings are ordered by *E* and, within each *E* group, by increasing *H*. (C) Total detected edges (positive plus negative tails, *α* = 0.05) across all 36 (*E, H*) combinations for tfnbs, ni_tfnbs, and fbc_tfnbs.

**Fig. S3.**
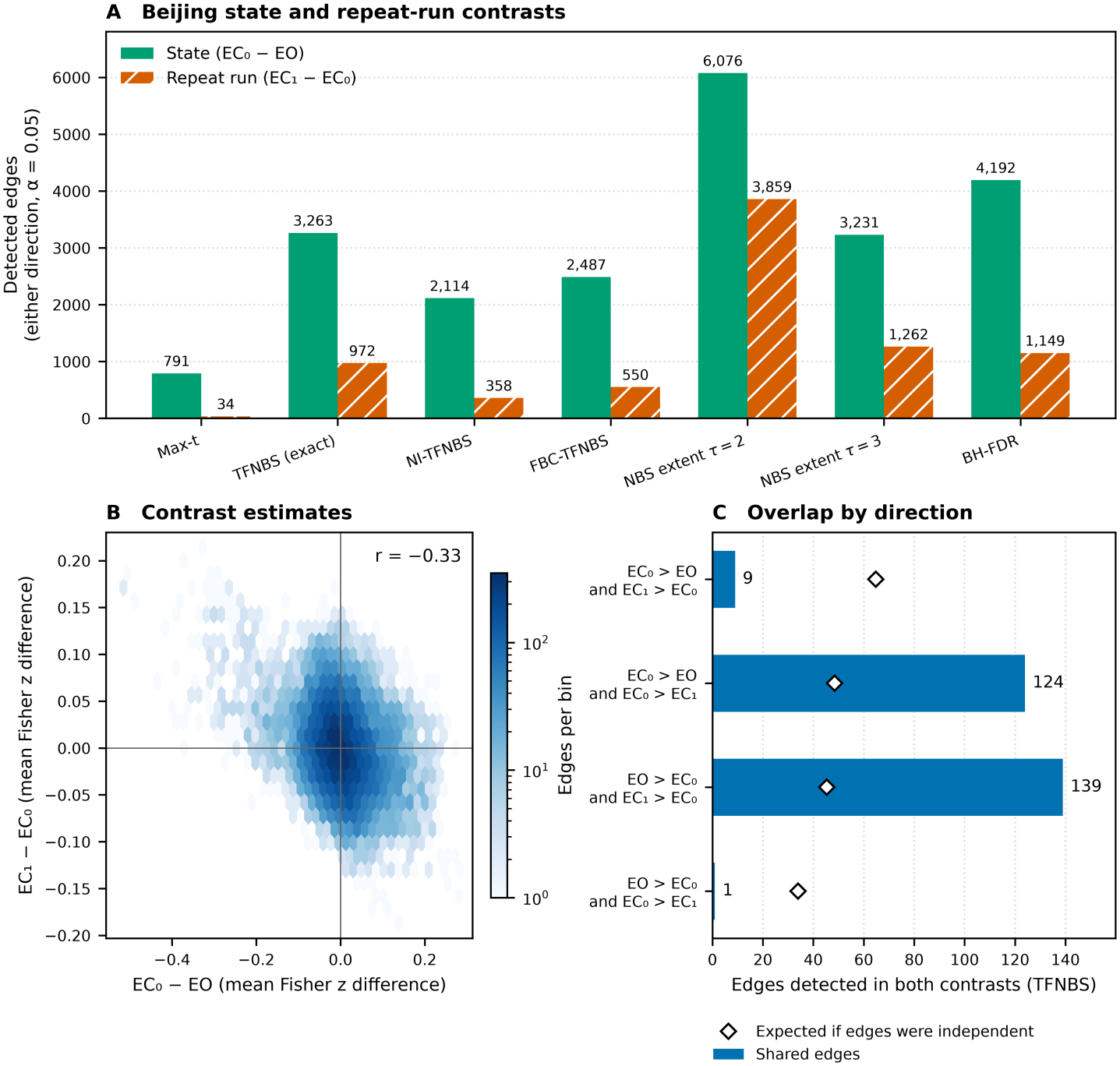
Beijing Open–Close primary state contrast (EC0 - EO, *n* = 48) and repeat eyes-closed contrast (EC1 - EC0, second minus first eyes-closed scan, *n* = 47; 5,000 permutations, *α* = 0.05). The contrasts share EC0 with opposite signs, so an inverse relation is expected and the comparison does not test specificity. (A) Detected edges in either direction across seven methods (tstat, exact tfnbs, ni_tfnbs, fbc_tfnbs, NBS *τ* = 2.0 and *τ* = 3.0 projected onto constituent edges, and bh_fdr). (B) Edge-wise contrast estimates across 16,471 edges (*r* = −0.33). (C) Edges detected by exact tfnbs in both contrasts, for each pairing of directions. Diamonds mark the overlap expected if edges were independent, a descriptive reference because connectivity edges are correlated.

**Fig. S4.**
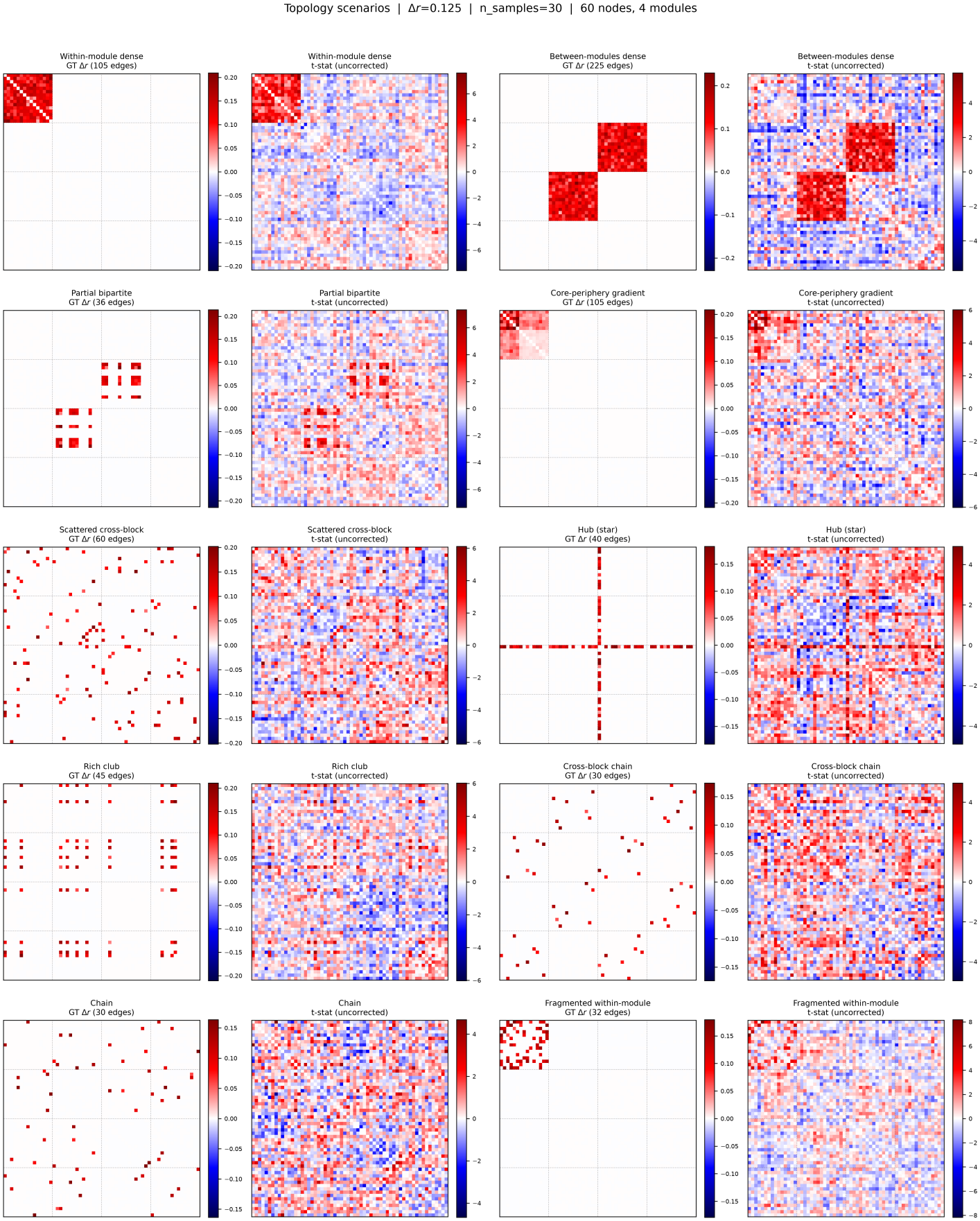
Gallery of the 10 planted synthetic effect topologies (*N* = 60 nodes, 4 modules, nominal Δ*r* = 0.125, *n* = 30 per group, seed=42): population ground-truth (GT) Δ*r* matrices (including edge-level perturbation noise and graded weights on weighted masks, with per-panel colorbars) alongside single-draw uncorrected two-sample *t*-statistic maps.

**Fig. S5.**
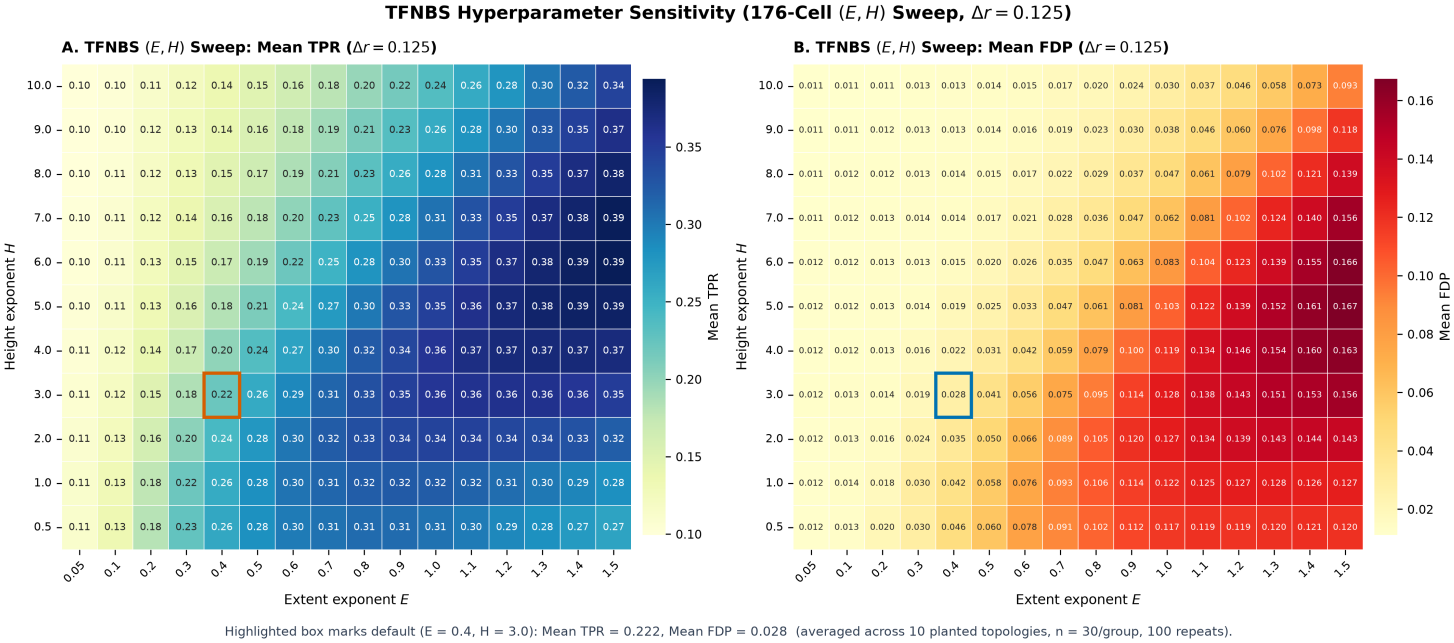
176-cell (*E, H*) hyperparameter sensitivity sweep for tfnbs at Δ*r* = 0.125 (*N* = 60, *n* = 30 per group, 100 repeats, averaged across 10 planted topologies, evaluated on the legacy 10-point fixed threshold grid, n=10). (A) Mean TPR and (B) mean FDP across (*E, H*), with the default (*E, H*) = (0.4, 3.0) highlighted (mean TPR 0.222, mean FDP 0.028).

## Notes

### Competing Interest Statement

The authors have declared no competing interest.

## References

Anderson, M.J., & Legendre, P. (1999). An empirical comparison of permutation methods for tests of partial regression coefficients in a linear model. Journal of Statistical Computation and Simulation, 62 (3), 271–303, 10.1080/00949659908811936

Baggio, H.C., Abos, A., Segura, B., Campabadal, A., Garcia-Diaz, A., Uribe, C., … Junque, C. (2018, June). Statistical inference in brain graphs using threshold-free network-based statistics. Human Brain Mapping, 39 (6), 2289–2302, 10.1002/hbm.24007

Benjamini, Y., & Hochberg, Y. (1995, January). Controlling the False Discovery Rate: A Practical and Powerful Approach to Multiple Testing. Journal of the Royal Statistical Society Series B: Statistical Methodology, 57 (1), 289–300, 10.1111/j.2517-6161.1995.tb02031.x

Buckner, R.L., Krienen, F.M., Castellanos, A., Diaz, J.C., Yeo, B.T.T. (2011). The organization of the human cerebellum estimated by intrinsic functional connectivity. Journal of Neurophysiology, 106 (5), 2322–2345, 10.1152/jn.00339.2011

Bullmore, E., & Sporns, O. (2009). Complex brain networks: graph theoretical analysis of structural and functional systems. Nature Reviews Neuroscience, 10 (3), 186–198, 10.1038/nrn2575

Cameron, C., Yassine, B., Carlton, C., Francois, C., Alan, E., András, J., … Pierre, B. (2013). The Neuro Bureau Preprocessing Initiative: Open sharing of preprocessed neuroimaging data and derivatives. Frontiers in Neuroinformatics, 7,, 10.3389/conf.fninf.2013.09.00041

Costumero, V., Bueichekú, E., Adrián-Ventura, J., Ávila, C. (2020, June). Opening or closing eyes at rest modulates the functional connectivity of V1 with default and salience networks. Scientific Reports, 10, 9137, 10.1038/s41598-020-66100-y

Craddock, R.C., James, G.A., Holtzheimer, P.E., Hu, X.P., Mayberg, H.S. (2012). A whole brain fMRI atlas generated via spatially constrained spectral clustering. Human Brain Mapping, 33 (8), 1914–1928, 10.1002/hbm.21333

Dai, W., Noble, S., Scheinost, D. (2022). The semi-constrained network-based statistic (scNBS): Integrating local and global information for brain network inference. Medical image computing and computer assisted intervention – MICCAI 2022 (Vol. 13435, pp. 396–405). Springer.

Diedrichsen, J., Balsters, J.H., Flavell, J., Cussans, E., Ramnani, N. (2009). A probabilistic MR atlas of the human cerebellum. NeuroImage, 46 (1), 39–46, 10.1016/j.neuroimage.2009.01.045

Di Martino, A., Yan, C.-G., Li, Q., Denio, E., Castellanos, F.X., Alaerts, K., … Milham, M.P. (2014, June). The autism brain imaging data exchange: Towards a large-scale evaluation of the intrinsic brain architecture in autism. Molecular Psychiatry, 19 (6), 659–667, 10.1038/mp.2013.78

Esteban, O., Markiewicz, C.J., Blair, R.W., Moodie, C.A., Isik, A.I., Erramuzpe, A., … others (2019). fMRIPrep: a robust preprocessing pipeline for functional MRI. Nature Methods, 16 (1), 111–116, 10.1038/s41592-018-0235-4

Fan, L., Li, H., Zhuo, J., Zhang, Y., Wang, J., Chen, L., … Jiang, T. (2016, August). The Human Brainnetome Atlas: A New Brain Atlas Based on Connectional Architecture. Cerebral Cortex, 26 (8), 3508–3526, 10.1093/cercor/bhw157

Fortin, J.-P., Cullen, N., Sheline, Y.I., Taylor, W.D., Aselcioglu, I., Cook, P.A., … Shinohara, R.T. (2018, February). Harmonization of cortical thickness measurements across scanners and sites. NeuroImage, 167, 104–120, 10.1016/j.neuroimage.2017.11.024

Fortin, J.-P., Parker, D., Tunç, B., Watanabe, T., Elliott, M.A., Ruparel, K., … Shinohara, R.T. (2017, November). Harmonization of multi-site diffusion tensor imaging data. NeuroImage, 161, 149–170, 10.1016/j.neuroimage.2017.08.047

Freedman, D., & Lane, D. (1983). A nonstochastic interpretation of reported significance levels. Journal of Business & Economic Statistics, 1 (4), 292–298, 10.1080/07350015.1983.10509354

Genovese, C.R., Lazar, N.A., Nichols, T. (2002). Thresholding of statistical maps in functional neuroimaging using the false discovery rate. NeuroImage, 15 (4), 870–878, 10.1006/nimg.2001.1037

Han, J., Zhou, L., Wu, H., Huang, Y., Qiu, M., Huang, L., … Qin, P. (2023, January). Eyes-Open and Eyes-Closed Resting State Network Connectivity Differences. Brain Sciences, 13 (1), 122, 10.3390/brainsci13010122

Hao, Z., Wang, P., Xia, X., Pan, Y., Dou, W. (2024, January). Threshold-Free Network-Oriented Statistics in Neuroscience. bioRxiv. Retrieved 2026-02-16, from https://www.biorxiv.org/content/10.1101/2024.01.03.574016v2

Helwig, N.E. (2019). Statistical nonparametric mapping: multivariate permutation tests for location, correlation, and regression problems in neuroimaging. Wiley Interdisciplinary Reviews: Computational Statistics, 11 (2), e1457, 10.1002/wics.1457

Johnson, W.E., Li, C., Rabinovic, A. (2007, January). Adjusting batch effects in microarray expression data using empirical Bayes methods. Biostatistics (Oxford, England), 8 (1), 118–127, 10.1093/biostatistics/kxj037

Laird, A.R., Fox, P.M., Eickhoff, S.B., Turner, J.A., Ray, K.L., McKay, D.R., … Fox, P.T. (2011). Behavioral interpretations of intrinsic connectivity networks. Journal of Cognitive Neuroscience, 23 (12), 4022–4037, 10.1162/jocn_a_00077

Laird, A.R., Lancaster, J.L., Fox, P.T. (2005). BrainMap: the social evolution of a human brain mapping database. Neuroinformatics, 3 (1), 65–78, 10.1385/NI:3:1:065

Larivière, S., Bayrak, Ş., Vos de Wael, R., Benkarim, O., Herholz, P., Rodriguez-Cruces, R., … Bernhardt, B.C. (2023). BrainStat: a toolbox for brain-wide statistics and multimodal feature associations. NeuroImage, 266, 119807, 10.1016/j.neuroimage.2022.119807

Liu, D., Dong, Z., Zuo, X., Wang, J., Zang, Y. (2013, October). Eyes-open/eyes-closed dataset sharing for reproducibility evaluation of resting state fMRI data analysis methods. Neuroinformatics, 11 (4), 469–476, 10.1007/s12021-013-9187-0

Medvedeva, T., Knyazeva, I., Masharipov, R., Korotkov, A., Cherednichenko, D., Kireev, M. (2026, May). Benchmarking resting state fMRI connectivity pipelines for classification: Robust accuracy despite processing variability in cross-site eye state prediction. Brain Informatics, 13 (1), 18, 10.1186/s40708-026-00305-1

Nichols, T.E., & Holmes, A.P. (2002). Nonparametric permutation tests for functional neuroimaging: a primer with examples. Human Brain Mapping, 15 (1), 1–25, 10.1002/hbm.1058

Noble, S., & Scheinost, D. (2020). The constrained network-based statistic: A new level of inference for neuroimaging. A.L. Martel et al. (Eds.), Medical image computing and computer assisted intervention – MICCAI 2020 (pp. 458–468). Springer International Publishing.

Patriat, R., Molloy, E.K., Meier, T.B., Kirk, G.R., Nair, V.A., Meyerand, M.E., … Birn, R.M. (2013, September). The effect of resting condition on resting-state fMRI reliability and consistency: A comparison between resting with eyes open, closed, and fixated. NeuroImage, 78, 463–473, 10.1016/j.neuroimage.2013.04.013

Phipson, B., & Smyth, G.K. (2010, October). Permutation P-values Should Never Be Zero: Calculating Exact P-values When Permutations Are Randomly Drawn. Statistical Applications in Genetics and Molecular Biology, 9 (1), Article39, 10.2202/1544-6115.1585

Power, J.D., Mitra, A., Laumann, T.O., Snyder, A.Z., Schlaggar, B.L., Petersen, S.E. (2014). Methods to detect, characterize, and remove motion artifact in resting state fMRI. NeuroImage, 84, 320–341, 10.1016/j.neuroimage.2013.08.048

Satterthwaite, T.D., Wolf, D.H., Ruparel, K., Erus, G., Elliott, M.A., Eickhoff, S.B., … Gur, R.E. (2013). Heterogeneous impact of motion on fundamental patterns of developmental changes in functional connectivity during youth. NeuroImage, 83, 45–57, 10.1016/j.neuroimage.2013.06.045

Schaefer, A., Kong, R., Gordon, E.M., Laumann, T.O., Zuo, X.-N., Holmes, A.J., … Yeo, B.T.T. (2018, September). Local-Global Parcellation of the Human Cerebral Cortex from Intrinsic Functional Connectivity MRI. Cerebral Cortex, 28 (9), 3095–3114, 10.1093/cercor/bhx179

Smith, S.M., & Nichols, T.E. (2009). Threshold-free cluster enhancement: addressing problems of smoothing, threshold dependence and localisation in cluster inference. NeuroImage, 44 (1), 83–98, 10.1016/j.neuroimage.2008.03.061

Thomas Yeo, B.T., Krienen, F.M., Sepulcre, J., Sabuncu, M.R., Lashkari, D., Hollinshead, M., … Buckner, R.L. (2011, September). The organization of the human cerebral cortex estimated by intrinsic functional connectivity. Journal of Neurophysiology, 106 (3), 1125–1165, 10.1152/jn.00338.2011

Tournier, J.-D., Smith, R., Raffelt, D., Tabbara, R., Dhollander, T., Pietsch, M., … Connelly, A. (2019, November). MRtrix3: A fast, flexible and open software framework for medical image processing and visualisation. NeuroImage, 202, 116137, 10.1016/j.neuroimage.2019.116137

van den Heuvel, M.P., & Sporns, O. (2011, November). Rich-Club Organization of the Human Connectome. The Journal of Neuroscience, 31 (44), 15775–15786, 10.1523/JNEUROSCI.3539-11.2011

Vinokur, L., Smith, R.E., Dhollander, T., Vaughan, D., Jackson, G.D., Connelly, A. (2023, June). Parameter sensitivity of network-based statistical inference. Preprint. Research Square. Retrieved from https://www.researchsquare.com/article/rs-3081615/v1

Winkler, A.M., Ridgway, G.R., Webster, M.A., Smith, S.M., Nichols, T.E. (2014, May). Permutation inference for the general linear model. NeuroImage, 92, 381–397, 10.1016/j.neuroimage.2014.01.060

Winkler, A.M., Webster, M.A., Vidaurre, D., Nichols, T.E., Smith, S.M. (2015). Multi-level block permutation. NeuroImage, 123, 253–268, 10.1016/j.neuroimage.2015.05.092

Yan, C., Liu, D., He, Y., Zou, Q., Zhu, C., Zuo, X., … Zang, Y. (2009). Spontaneous Brain Activity in the Default Mode Network Is Sensitive to Different Resting-State Conditions with Limited Cognitive Load. PLOS ONE, 4 (5), e5743, 10.1371/journal.pone.0005743

Yu, M., Linn, K.A., Cook, P.A., Phillips, M.L., McInnis, M., Fava, M., … Sheline, Y.I. (2018). Statistical harmonization corrects site effects in functional connectivity measurements from multi-site fMRI data. Human Brain Mapping, 39 (11), 4213–4227, 10.1002/hbm.24241

Zalesky, A., Cocchi, L., Fornito, A., Murray, M.M., Bullmore, E. (2012, April). Connectivity differences in brain networks. NeuroImage, 60 (2), 1055–1062, 10.1016/j.neuroimage.2012.01.068

Zalesky, A., Fornito, A., Bullmore, E.T. (2010, December). Network-based statistic: identifying differences in brain networks. NeuroImage, 53 (4), 1197–1207, 10.1016/j.neuroimage.2010.06.041

